# Investigating cardio-respiratory effects of auricular vagus nerve stimulation using a double-blind sham-controlled within-participant design

**DOI:** 10.64898/2026.12.15.773061

**Authors:** K.V. Wellstein, L. Köchli, N. Zahnd, M. Baumgartner, M. Haldemann, N. Friedli, S. Marino, L. Kapfer, H. Schmidt, T. Bischof, S. Kampusch, E. Kaniusas, M. Tittgemeyer, F.H. Petzschner, S. Iglesias

**Affiliations:** Translational Neuromodeling Unit, University of Zurich & ETH Zurich, Switzerland; Centre for Neuroimaging Sciences, Institute of Psychiatry, Psychology and Neuroscience, King’s College London, United Kingdom; Technische Hochschule Köln, University of Applied Sciences, Germany; Institute of Biomedical Electronics, Technical University of Vienna, Austria; Max Planck Institute for Metabolism Research, Cologne, Germany; University of Cologne, Faculty of Medicine and University Hospital Cologne, Cologne Excellence Cluster on Ageing and Ageing-Associated Diseases (CECAD); Department of Neurology and Neurosurgery, McConnell Brain Imaging Centre, Montreal Neurological Institute, Modern Diet and Physiology Research Centre, McGill University; Montreal, Canada; Department of Cognitive and Psychological Sciences, Brown University, USA; Robert J. and Nancy D. Carney Institute for Brain Science, Brown University, USA

## Abstract

Interoception has become a major area of research in cognitive neuroscience and computational psychiatry. However, investigating interoceptive processes remains a major challenge due to the closed-loop nature of brain-body interactions. Auricular vagus nerve stimulation (aVNS) has emerged as a promising tool for investigating interoceptive processes by perturbing afferent vagal pathways involved in interoceptive signaling. However, methodological heterogeneity, particularly regarding stimulation intensity and sham controls, has left its physiological efficacy uncertain.

We conducted an active sham-controlled, double-blind, within-participants study using percutaneous aVNS (paVNS). Forty healthy participants (20 female, mean age 25.68 years) completed four visits: one active sham stimulation and three verum stimulation visits calibrated relative to each participant’s detection threshold (DT; below-, at-, and above-DT).

We investigated the effect of different paVNS amplitudes on cardiac and respiratory outcomes, including heart rate variability, respiratory variability, and blood pressure. Across all stimulation amplitudes, Bayesian repeated-measures ANCOVAs favored the null model for all outcomes. Evidence against an effect of paVNS relative to active sham was strong for heart rate, respiratory rate, respiratory variability and blood pressure (BF₀₁ = 19 to 22), moderate for heart rate variability (BF₀₁ = 4.1), and weak for respiratory depth (BF₀₁ = 2.1 to 3.0).

These findings indicate that, under rigorously controlled experimental conditions, paVNS does not measurably modulate peripheral autonomic physiology in healthy individuals, even across stimulation intensities spanning perceptual DTs. While this challenges the use of cardio-respiratory measures as physiological markers of successful aVNS, it leaves open the possibility that vagal stimulation may influence central interoceptive processing without producing measurable peripheral autonomic effects.

## INTRODUCTION

Dysregulation of the communication between the body and the brain is increasingly recognized as a fundamental feature of numerous psychiatric, psychosomatic, and neurological disorders, including depression, anxiety, chronic pain, and functional somatic syndromes (Dunn et al., 2010; Paulus & Stein, 2010; Harrison, et al., 2021; Koch et al., 2019; Livermore et al., 2024; Petzschner et al., 2017; Stephan et al., 2016; Khalsa et al., 2018). Across these conditions, disturbances in the processing and regulation of internal bodily signals have been proposed to contribute to maladaptive emotional, cognitive, and behavioural states (Critchley & Garfinkel, 2017; Gray et al., 2007; Greenwood & Garfinkel, 2025; Krieger & Skibicka, 2025a; Tsakiris & Critchley, 2016). This body-brain interplay comprises two distinct but tightly coupled components subsumed under the term “interoception”.

On one side of the coin, interoception refers to the afferent processing of internal states. Specifically the comprehensive process by which the nervous system senses, interprets, and integrates signals originating from within the body, providing a moment-to-moment mapping of the body’s internal landscape across both conscious and unconscious levels (Khalsa et al., 2018; Petzschner et al., 2022). These interoceptive signals originate from multiple physiological systems, including the cardiovascular, respiratory, gastrointestinal, immune, and endocrine systems.

However, on the other side of the coin, interoception encompasses more than the passive registration of bodily signals. The brain exerts descending influence through bodily regulation, engaging homeostatic and allostatic mechanisms to modify physiological states (Sterling, 2012; Stephan et al., 2016; Sennesh et al., 2022). While conceptually distinct, these processes are functionally inseparable. Indeed, contemporary theoretical accounts conceptualize brain-body interactions as a dynamic inference-control loop in which the brain continuously generates predictions about internal bodily states, updates these predictions using incoming interoceptive information, and initiates regulatory responses to maintain physiological stability (Petzschner et al., 2022; Petzschner et al., 2017; Pezzulo et al., 2015; Sennesh et al., 2022; Seth et al., 2012; Wang & Chang, 2024).

Thus, perception of bodily states and physiological regulation are fundamentally intertwined: regulatory actions alter bodily physiology, thereby shaping future interoceptive inputs in an ongoing closed-loop process.

However, this closed-loop nature of brain-body interactions, combined with the fact that bodily signals are not consciously accessible, poses experimental challenges for testing interoceptive processes (Garfinkel et al., 2022; Khalsa et al., 2018). While existing experimental paradigms have provided important insights into interoceptive awareness and perception, they often involve a (meta-) cognitive component with participants being instructed to (i) direct their conscious awareness toward a bodily signal (Hodossy et al., 2021; Montoya et al., 1993; Müller-Schrader et al., 2025; F. H. Petzschner et al., 2019) and/or (ii) interpret the signal by counting heartbeats, detecting frequency, or detecting other changes in the body (Brener & Ring, 2016; Critchley & Garfinkel, 2017; Dyck et al., 2016; Garfinkel et al., 2016; Harrison, Garfinkel, et al., 2021; Legrand et al., 2022; Murphy et al., n.d.; Schandry, 1981; Yates et al., 1985).

Other experimental paradigms capture how stimulus perception and physiological signals interact on a subconscious level by time-locking stimulus presentations to the cardiac cycle (Garfinkel & Critchley, 2016; Ambrosini et al., 2019; Al et al., 2021; Richter et al., 2017). However, these approaches largely remain observational and provide limited opportunities to causally manipulate the flow of interoceptive information to test how signals propagate through the interoceptive inference-control loop. Consequently, there remains a need for experimental methods capable of perturbing body-brain communication in a controlled and mechanistically interpretable manner.

One example of such an approach we could identify is administering a β-adrenergic receptor agonist (e.g. isoproterenol), which directly alters the cardiac system via peripheral adrenergic stimulation (Khalsa et al., 2009; Smith et al., 2021; Teed et al., 2022). Another promising and potentially less involved avenue is provided by the vagus nerve (VN), the principal bidirectional communication pathway between the body and the brain. The VN continuously conveys information regarding cardiovascular, respiratory, gastrointestinal, metabolic, and immune states while simultaneously enabling central regulation of autonomic physiology. It is the largest cranial nerve and directly connects brainstem nuclei and visceral organs (Berthoud, 2008;

Berthoud & Neuhuber, 2000). The VN consists of axons that originate from the nucleus ambiguus and the dorsal motor nucleus of the medulla and are projected to the nucleus tractus solitarii (NTS) and spinal trigeminal nucleus (Berthoud & Neuhuber, 2000a; Erman, 2009). Importantly, approximately eighty percent of vagal fibres are afferent, transmitting sensory information from peripheral organs to the NTS in the brainstem (Berthoud & Neuhuber, 2000a; Butt et al., 2020a). From there, visceral information is distributed to a broad network of subcortical and cortical regions involved in autonomic regulation, valuation, learning, motivation, emotion, and decision-making in humans (e.g., Krieger & Skibicka, 2025; McIntyre et al., 2012; Menon & Uddin, 2010; Sterpenich et al., 2006) and animals (e.g., Deng et al., 2021; Han et al., 2018; Holt et al., 2025). Through these pathways, the brain does not merely respond to physiological changes but continuously updates internal models of bodily need and generates adaptive responses to maintain homeostasis (Petzschner et al., 2022; Petzschner et al., 2017; Pezzulo et al., 2015; Sennesh et al., 2022; Seth et al., 2012; Wang & Chang, 2024).

Recent discoveries have substantially revised traditional views of vagal signalling. Rather than constituting a uniform interoceptive pathway, vagal afferents appear highly specialized and functionally organized (Huang et al., 2025; Rossetti et al., 2025; Zhao et al., 2022). Distinct populations of vagal sensory neurons selectively encode different physiological modalities, including nutrient availability, mechanical stretch, cardiovascular signals, inflammatory mediators, and immune activity (Goggins et al., 2022; Mazzone & Undem, 2016; Pavlov & Tracey, 2012; Rossetti et al., 2025). These specialized pathways project to defined subregions of the NTS, creating structured neural representations of the body’s internal state. Particularly striking evidence has emerged from animal studies of neuroimmune communication, demonstrating that individual vagal sensory neurons can selectively respond to distinct inflammatory cytokines and encode immune activity through differentiated patterns of neural activity (Goggins et al., 2022; Huerta et al., 2025).

Given its central role in body-brain communication, the VN has become an important target for therapeutic neuromodulation (Kollarik et al., 2010; Lenox & Frazer, 2002; Manta et al., 2009; Nemeroff et al., 2006). Vagus nerve stimulation (VNS) has shown efficacy in conditions including treatment-resistant depression, epilepsy, chronic pain, and inflammatory disorders, highlighting the broad influence of vagal circuits on neural and physiological function (e.g., Penry & Dean, 1990; Ness et al., 2000; Sackeim et al., 2001; Hord et al., 2003; Aaronson et al., 2013; Wheless et al., 2018; González et al., 2019; Goggins et al., 2022, with the first reported use of VNS dating back to Corning et al. (1883), see Lanska, 2002). Beyond its therapeutic potential, VNS offers a unique experimental tool for investigating interoceptive processes. By directly perturbing pathways involved in the transmission of bodily information, VNS provides an opportunity to causally examine how changes in interoceptive signalling influence physiological regulation and potentially higher-order cognitive and affective processes (Klein et al., 2021; Paciorek & Skora, 2020; Weng et al., 2021).

However, invasive VNS, as used in the studies above, requires a surgical procedure and poses non-negligible risks and side effects for patients. Auricular VNS (aVNS) may be more useful for investigating interoceptive processes due to its minimally invasive nature and the auricular branch of the VN (ABVN), which primarily consists of afferent connections that relay information to the brainstem (Butt et al., 2020; Kaniusas et al., 2019). Stimulating the ABVN via the external ear thus offers the possibility of selectively engaging ascending body-to-brain signaling while avoiding many of the risks associated with surgically implanted stimulators (Verlinden et al., 2016; Yap et al., 2020).

Through projections from the NTS to autonomic regulatory circuits, aVNS has been proposed to influence cardiac and respiratory physiology and thereby modulate components of the interoceptive inference-control loop. Specifically, the dorsal motor nucleus of the vagus (DMV) sends parasympathetic efferents that regulate cardiac and pulmonary activity (de Souza et al., 2024; Machhada et al., 2015; Murray et al., 2016). Animal studies have shown that activating vagal efferents induces bradycardia during expiratory phases of the respiratory cycle and thus plays a key role in allostatic control via, e.g., the baroreceptor reflex (Davidson et al., 1976; Katona et al., 1970; Koizumi et al., 1985; Levy, 1971). The afferent pathway of the ABVN relays information to the NTS, which then activates the nucleus ambiguus and the dorsal vagal nucleus, which have been shown to increase heart-rate variability (HRV) (Berthoud & Neuhuber, 2000b; Murray et al., 2016). Another indirect pathway from the auricle to the NTS to the caudal ventromedial medulla has been shown to control cardiac activity via GABAergic neuronal activity (Cutsforth-Gregory & Bennaroch, 2017).

However, despite rapidly increasing interest in aVNS, evidence regarding its physiological effects remains inconsistent. Reported effects on cardiac and respiratory measures, including HRV, vary substantially across studies, making it difficult to draw firm conclusions regarding the efficacy and specificity of vagal stimulation (Wolf et al., 2021). Several methodological factors likely contribute to this variability. Existing studies differ considerably with respect to stimulation sites, stimulation parameters, sham-control procedures, and experimental designs (Burger et al., 2020; Farmer et al., 2021; Verma et al., 2021; Wolf et al., 2021; Yap et al., 2020). For instance, the majority of aVNS studies have not included sham-controlled designs or vary regarding the implementation of sham conditions with respect to (i) verum and sham stimulation site, whether (ii) stimulation currents were issued in the sham condition (active sham) or not (passive sham), whether (iii) the sham-controlled design was within or between participants (De Couck et al., 2017; Borges et al., 2019a; Alicart et al., 2021; Borges et al., 2021; Borgmann et al., 2021; Poppa et al., 2022; Shen et al., 2022). This poses a potential confound since both passive sham (no stimulation), which fails to control for the somatosensory sensation of electricity, and active sham, which may be clearly felt at a different anatomical location could cause reported effects. Thus, these effects may not be driven by specific vagal afferent modulation but rather by nonspecific arousal and expectation effects arising from cutaneous sensations and beliefs about the underlying stimulation condition.

Furthermore, there is additional variability across aVNS studies in stimulation parameters, such as stimulation patterns, amplitudes, and frequencies (Butt et al., 2020b; Wolf et al., 2021). In particular, there is a critical lack of knowledge regarding the dose-response relationship of aVNS (but see Cimpianu et al., 2017 and Badran et al., 2018). The majority of studies administer stimulation at “perceptible but not painful” intensities, conflating nerve activation with sensory perception (Borgmann et al., 2021; Ellrich, 2011; Frangos et al., 2015; Kaniusas et al., 2020, 2020; Kühnel et al., 2020; Llanos et al., 2020; Poppa et al., 2022; Weber et al., 2021). This leaves a vital question unanswered: Can aVNS elicit physiological changes at intensities *below* participants’ perceptual detection thresholds (DTs) (Farmer et al., 2021)? Resolving this question is important for both theoretical and methodological reasons. If physiological effects can occur in the absence of conscious perception, this would provide strong evidence that vagal stimulation can influence interoceptive processing independently of explicit awareness. Furthermore, sub-threshold stimulation would offer ideal conditions for double-blind experimentation by minimizing expectancy and placebo effects.

To address these questions, we investigated the effect of aVNS on cardiac and respiratory dynamics using a double-blind, active sham-controlled, within-participants design. Forty healthy participants completed four visits: three verum conditions (applied to cymba concha, the cavity of the concha, and the triangular fossa) with stimulation amplitudes calibrated to their individual detection thresholds (Below-DT, At-DT, and Above-DT) and one active sham condition (earlobe stimulation; Butt et al., 2020; Peuker & Filler, 2002). Across all visits, we employed percutaneous aVNS (paVNS) with needle electrodes rather than the standard surface electrodes used in transcutaneous aVNS (taVNS). This approach circumvents the variable impedance of the skin barrier and minimizes current diffusion across the skin around the stimulation sites and maximizes anatomical specificity. This design allowed us to assess the dose-dependent effects of aVNS on the inference-control loop while strictly controlling for sensory confounds. Furthermore, by systematically comparing sub-threshold, threshold, and supra-threshold intensities against an active sham, we can disentangle the specific contribution of stimulation amplitude to physiological response.

All analyses were pre-registered (time-stamped analysis plan: https://zenodo.org/records/7956074; Wellstein et al., 2023) and utilized Bayesian statistics to quantify the evidence for the presence or absence of physiological effects.

## MATERIALS AND METHODS

### Study Design

We employed a sham-controlled, double-blind, within-participants paVNS design. Participants completed four separate study sessions: three verum stimulation sessions with stimulation amplitudes calibrated to participants’ individual detection threshold (DT): (1) Sub-threshold (Below-DT), (2) Threshold (At-DT), and (3) Supra-threshold (Above-DT) and one active sham stimulation session. The three verum sessions targeted the auricular branch of the vagus nerve (ABVN) at the cymba concha, the cavity of the concha, and the triangular fossa, while the active sham session involved stimulation of the earlobe at the detection threshold intensity (at DT).

Each participant was assigned four stimulation sets, which were stored in four sealed envelopes. On each visit, the experimenter interacting with the participant applied five needle electrodes, including the two electrodes on the earlobe. The electrodes were connected to stimulation cables, which were labelled numerically, indicating whether the respective electrodes were to be placed on the auricle (electrodes one, two, and three) or on the earlobe (electrodes four and five). In the verum stimulation sets, electrodes labelled one, two, and three were active while electrodes four and five were not in use, i.e., cut off from any current flow. Conversely, in the sham stimulation set, electrodes four and five were active while the electrodes applied to the auricle were not in use. The stimulation sets did not reveal which subsets of electrodes were actively in use during a given visit, keeping the experimenter blind to the condition. The second experimenter, who operated the task and recording computers, did not interact with the participant, as they could potentially infer whether the participant was in a sham or verum condition based on the task code.

Each study session followed a standardized percutaneous aVNS (paVNS) protocol divided into two parts: (1) Threshold Determination and (2) Stimulation Blocks (see **Figure 1**).

**Figure 1.**
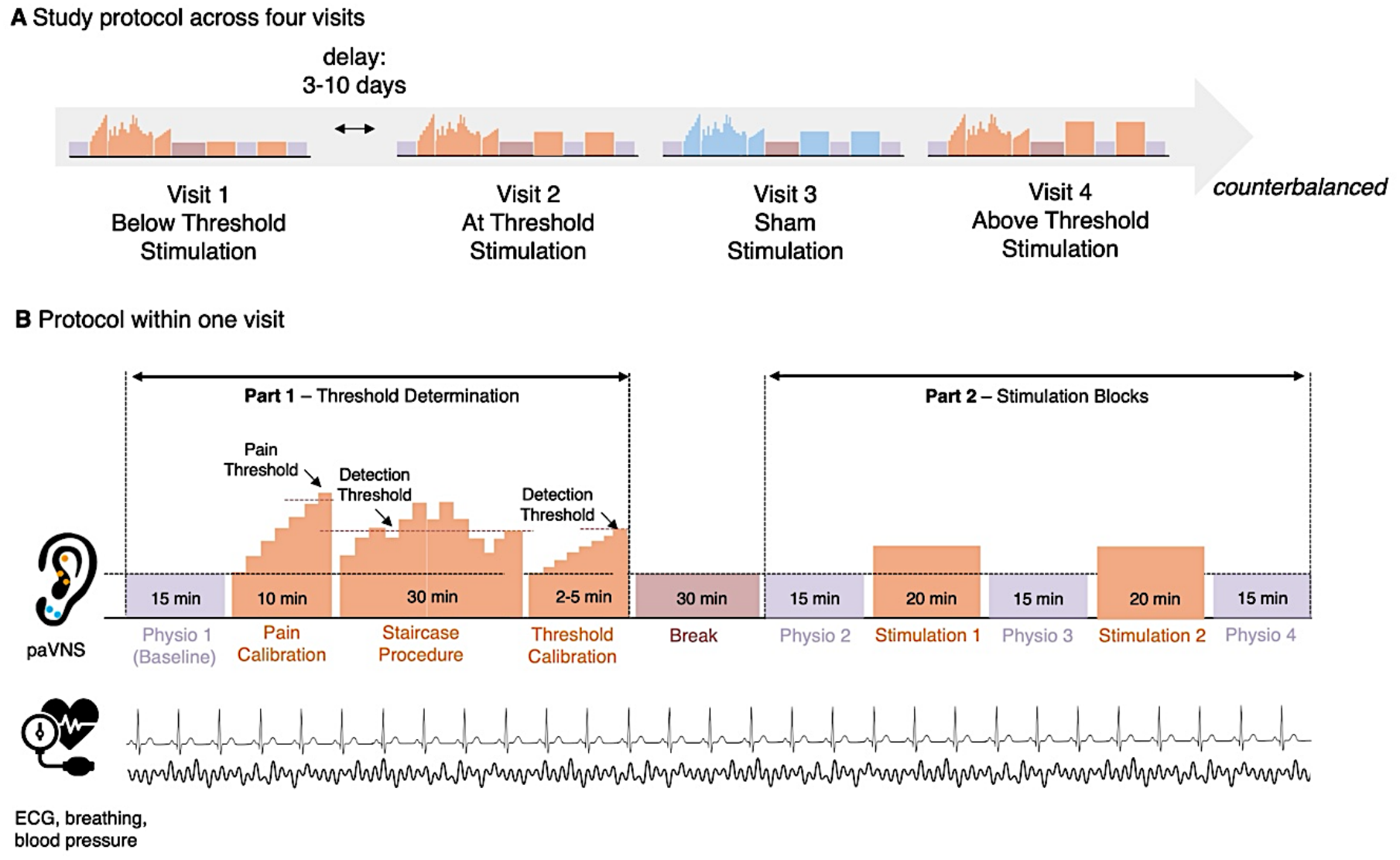
Graphical representation of the percutaneous auricular Vagus Nerve Stimulation (paVNS) protocol. One paVNS protocol consisted of two parts: Part 1, determination of detection threshold and part 2, constant paVNS stimulation blocks. Icons on the left introduce (i) the stimulation procedure represented by an ear (3 orange dots = verum stimulation sites, 2 blue dots = active sham stimulation sites), (ii) the different tasks participants engaged in and their durations, and (iii) the physiological data that was acquired. **A. Study protocol across visits** shows an overview of the entire study and its four visits. Visits were always three to ten days apart and the visit order was counterbalanced across participants. **B. Protocol within one visit** provides an overview of a single stimulation visit. **Part 1,** Threshold Determination: consisted of a first baseline measurement of all the physiological data including 12-channel ECG data, beat-by-beat finger pressure data, and respiratory belt data, without any previous paVNS issued (*physio 1*). That was followed by several stepwise paVNS procedures. The first procedure, *pain Calibration*, was done to assess participants’ individual pain thresholds by issuing stimulation bursts that increased in 50mV stimulation amplitude steps. After each stimulation burst, participants were asked to report whether they felt the stimulation, and once they indicated having felt the stimulation, they were asked whether the stimulation was painful, which was used as a stop-rule and saved as participants’ individual pain thresholds. All subsequent stepping procedures stimulated up to maximum 50mV below that individual pain threshold. The two staircase procedures used either a 3-up/1-down rule (*ascending staircase*) or the other way around (*descending staircase*) to approximate participants’ detection thresholds (DTs). The stopping rule was 18 reversals (direction changes). The last procedure (*threshold calibration*) was another simple stepping up procedure similar to the *pain calibration* procedure, but with smaller amplitude-steps (10mV). The *threshold calibration* procedure terminated when participants indicated that participants had detected a stimulation. After part 1 participants had a 30-minute break, during which they could stand up and walk around for a bit. In **part 2** of the protocol, participants’ physiological data was acquired without any stimulation again (*physio 2*), after which they received two 20-minute paVNS blocks (*stimulation 1* and *stimulation 2*) at a stimulation amplitude determined by the average DTs of the two staircases in part 1 and the stimulation visit they were in (at DT, below DT, above DT, or sham). Active sham stimulation was delivered with stimulation amplitudes at DT but targeting stimulation electrodes placed at the earlobe (represented by blue dots on ear icon). After *stimulation 1* and *stimulation 2* participants’ physiological signals were assessed again without interference from stimulation bursts (*physio 3* and *physio 4*, respectively). Stimulation conditions were randomized across participants.

Throughout both phases, physiological data were continuously acquired, including 12-lead electrocardiography (ECG), continuous beat-to-beat blood pressure (finger plethysmography), and respiration (chest belt). In the first part, participants’ pain thresholds and DTs were determined using adaptive procedures. In the second part, participants were stimulated continuously in twenty-minute blocks at an amplitude determined by both their individual DTs and the stimulation condition. The study was approved by the local ethics committee (Cantonal Ethics Commission (KEK): 2019-00985) and the competent authority (Swissmedic: 10000572).

### Participants

A total of 82 healthy participants were invited to take part in the study. All participants were screened with a 12-channel ECG monitor (Schiller Cardiovit AT-102 plus) in a recumbent position for irregular heart activity and potential cardiac contraindications to VNS, as predefined and assessed by a cardiologist.

Participants were excluded from participating in the study if they failed the ECG screening or if they fulfilled any of the following exclusion criteria: current psychiatric/psychological disorders, current physical disorders, past or present regular smoking or drug use, and paVNS safety criteria, which included heart rates below 50 beats per minute and reported needle aversion (see the full list of exclusion criteria in the Appendix). Initially, six participants were excluded based on the exclusion criteria, another six were excluded based on their ECG, and three participants decided to discontinue the study due to time constraints (**Table 1**).

**Table 1.**
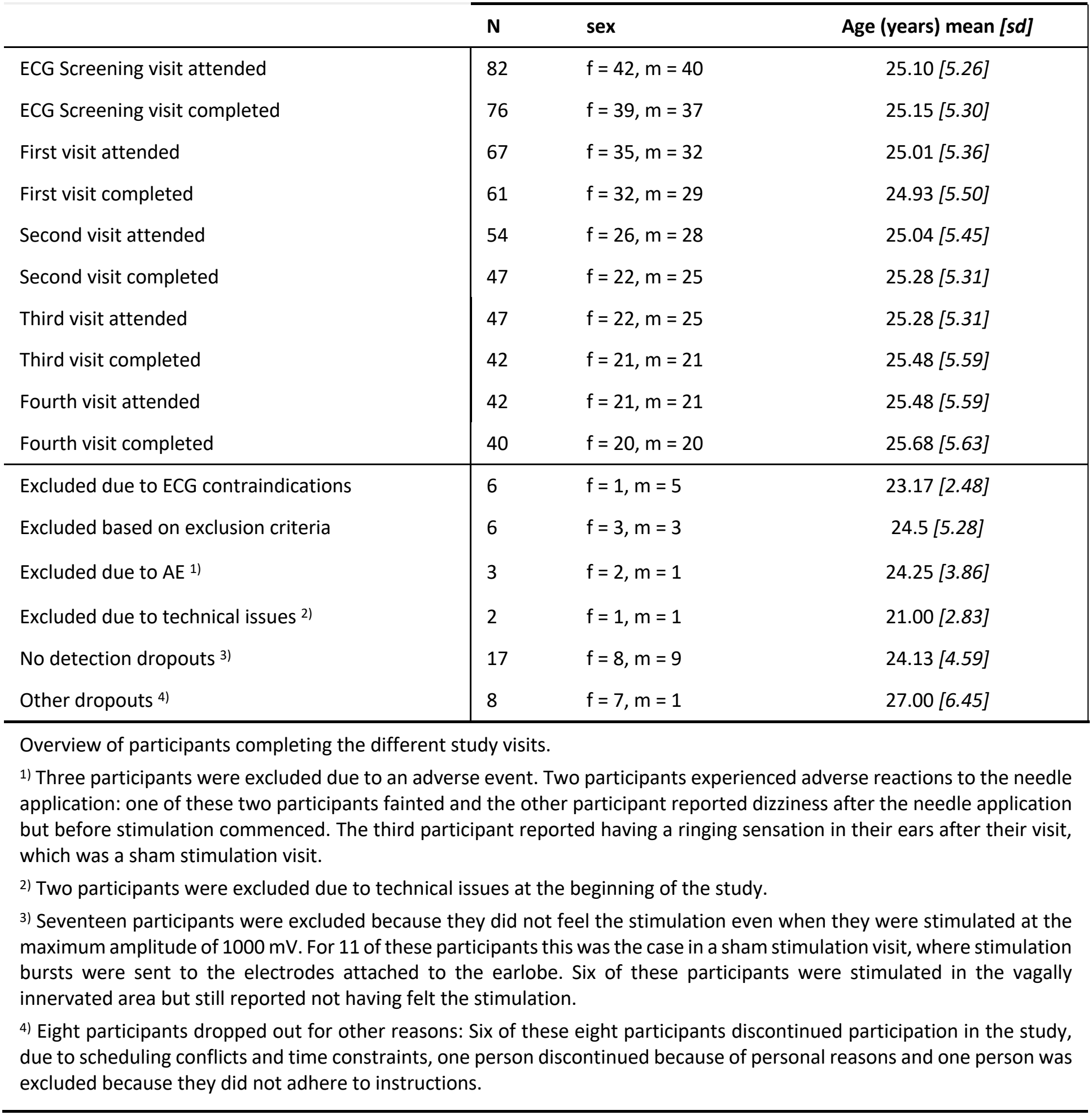
Included and excluded participants.

Thus, 67 healthy participants took part in the first study visit, 61 of whom completed the first visit of the stimulation study. During the first visit, five participants were excluded because they did not feel the stimulation during part 1 of the paVNS protocol and one participant was excluded because they had an adverse reaction to the needle electrodes. After the first visit, five participants discontinued the study due to time constraints and personal reasons; one person discontinued due to an adverse event after the study visit and one person was excluded by the study coordinator due to an adverse event during the visit. During the second visit, six participants dropped out of the study because they did not feel the stimulation and one participant dropped out because of a technical error. During the third visit, four participants dropped out due to not feeling the stimulation and one due to a technical error. Of the 42 participants invited to the fourth visit, 2 did not feel the stimulation and thus did not complete the last visit.

Overall, 40 participants (20 female) aged between 18 and 40 (mean=25.68, *sd=*5.63) completed all four study sessions. For each participant, each study session was separated by at least three days and at most ten days and took place at the same time of day to avoid circadian influences. Nineteen of the 40 participants completed every experimental visit on the same day of the week. Participants were rescheduled when they did not adhere to the predefined duties, including alcohol consumption 24 h before a stimulation visit or drug, pain medication, or antibiotic intake seven days before a stimulation visit. This was the case for one participant. Because this study was conducted during the Covid-19 pandemic, participants were also rescheduled when they had been vaccinated less than 30 days before a study visit. This was the case for six participants.

### Detection Threshold (DT) Estimation

We used several procedures to determine participants’ detection thresholds (DT) in the first part of the study session (**Figure 1**). The first procedure was a simple stepping-up procedure starting with stimulation currents issued at 0 mV and then stepping up in 50 mV increments until participants reported that the stimulation was painful (*pain calibration*). The individual pain thresholds were saved and used as an upper limit for all subsequent stimulation amplitudes in the session. To prevent any future stimulations from being painful, this upper limit was defined as pain threshold minus 50 mV. The pain calibration procedure was followed by two alternative forced-choice staircase procedures with a weighted up/down method using a 1 up / 3 down (*descending staircase*) or 3 up / 1 down (*ascending staircase*) rule.

The choice of this ratio was based on the recommendations of García-Pérez (1998; 2001). For 1/3 step rules, a ratio of 0.7393 showed robust convergence at 83.15% detection, which would call for a 20mV / 27.05mV step ratio based on Equation 1 (Equatio n5.2 in Kingdom & Prins, 2016):

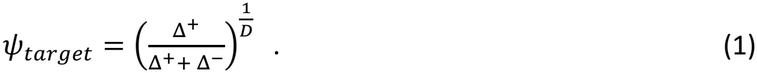

In Eq. 1, *ψ* denotes the estimated proportion of the stimuli detected by the participant, Δ^+^ represents the larger step size and the step which goes in the staircase direction (i.e., step up for simpleUp staircases and step down for simpleDown staircases), Δ^−^ denotes the step size in the opposite direction, and *D* represents the denominator of the step rule (i.e., in our case *D* = 3). Due to technical limitations of the paVNS device (the minimum step size possible was 10 mV), we were not able to implement these exact numbers and thus used Δ^+^= 30 mV for the larger step and Δ^−^= 20 mV for the smaller step. This corresponds to 84.34% detection based on Eq. 1, thus resulting in DTs indicating that participants perceive the signal 84.34% of the time. In an ascending staircase for example, stimulation amplitudes are increased until a participant reports having felt the stimulation for the first time, which is followed by 30mV step down. After that the 3/1 rule is implemented, where the same stimulation amplitude is applied until a participant indicates not having felt the stimulation three times in a row. In that case the ascending staircase would take a 20mV step up, and so on. The staircase procedures were terminated once participants reached 18 reversals (changes in direction in the staircase) in each staircase (Kaernbach, 1991; Kingdom & Prins, 2016). The DTs of each staircase were computed as a mean of the stimulation amplitudes of the last 10 reversals, these numbers were then averaged again across both staircases resulting in the final *main DT* informing part two of the stimulation experiment.

Finally, participants were stimulated using another simple stepping-up procedure (*threshold calibration*) with 10mV step-sizes that terminated once participants indicated having felt the stimulation (*threshold calibration DT*).

### Vagus Nerve Stimulation

The auricular somatosensory branch of the VN was stimulated using a proprietary, miniaturized, battery-operated voltage-controlled device consisting of an electronic board and a battery embedded in a plastic case, provided by TU Wien (Institute of Biomedical Electronics). The paVNS device issued both biphasic and triphasic rectangular electric pulses (pulse width 500 μs) which were issued via two (sham electrodes on the earlobe) or three (verum electrodes in the auricle) sterile needles respectively (**Figure 2**), based on recommendations by (Kaniusas et al., 2020).

**Figure 2.**
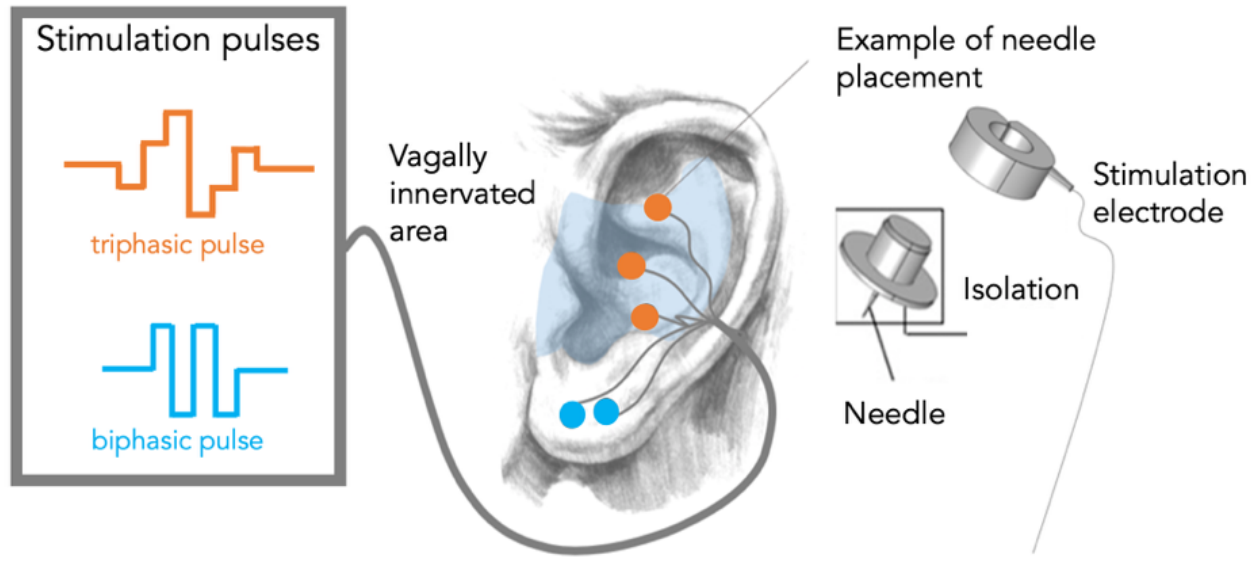
Schematic representation of the paVNS electrode placement. (Figure amended with permission from Kampusch et al., 2015). The three verum electrodes (orange dots) were placed in the shaded area (light blue), specifically the cymba concha, the cavity of the concha, and the triangular fossa, which are mostly innervated by VN. The two sham electrodes were placed on the ear lobe (blue dots), which is thought to be innervated by non-VN nerves (Peuker & Filler, 2002). Verum stimulation was issued with triphasic rectangular pulses similar to the pattern shown in orange, sham stimulation was issued with biphasic pulses (see blue pattern) because placing more than two needle electrodes on each individual’s earlobe was not feasible.

Stimulation currents were issued with a 300-ms burst duration and total stimulation time of 2 seconds and with a frequency of 1Hz. The device was accessed and operated with MATLAB (2018b) running on a lab computer (Intel(R) Core i7-8700km, 32GB RAM, OS: Windows 10) via USB cable connection. The stimulation bursts were (together with the physiological signals) monitored with LabChart8 running on another computer (also Intel(R) Core i7-8700km, 32GB RAM, OS: Windows 10).

The stimulation electrodes were coupled to the device through stimulation wires, which were then connected to disposable needles that could be applied to the external ear. The stimulation sites were identified based on the following three criteria: (i) site with the highest probability of vagal innervation, which was identified as the cymba concha based on an anatomical study (Peuker & Filler, 2002), (ii) vicinity to big blood vessels (determined by shining a green light from behind the ear which made the vessels visible), and finally (iii) practicability, i.e. surfaces in the auricle that were flat enough to stably place the electrode. In the sham condition, electrical pulses were sent by the paVNS device but directed to the earlobe, an area which has been shown not to be innervated by the VN (Peuker & Filler, 2002). The paVNS was controlled using custom-written scripts. Stimulation amplitudes were automatically determined and sent to the paVNS device without any manual intervention. Stimulation currents targeting the vagally innervated area did not exceed 1000 mV based on paVNS safety criteria (i.e., stimulation did not exceed 0.2 mA for the estimated load impedance of 5kΩ, Kaniusas et al., 2020).

### paVNS protocol

In part 2 of the stimulation protocol, participants were continuously stimulated for 20 minutes twice with a 15-minute break in between (**Figure 1**). The stimulation strength used was based on the *main DT* determined by the two staircases from part 1 of the paVNS protocol, and the stimulation condition participants were in: (i) stimulation *at DT*, (ii) stimulation *below DT,* (iii) stimulation *above DT,* or (iv) *active sham* stimulation. The order of the stimulation conditions across study sessions was randomized across participants using a Latin Square permutation method (Winer, 1962). If participants were in an *above* or *below DT* session, they received paVNS that was 100 mV higher or lower than the determined *main DT*, respectively. If participants were in an *at DT* or *sham* session, they received paVNS using the amplitude that corresponded to the *main DT* in the respective condition. However, active sham stimulation involved sending stimulation bursts to the earlobe and not to the vagally innervated area (**Figure 2**). The task code for the pVNS protocol can be found here: https://gitlab.ethz.ch/tnu/code/wellsteinetal_pvns_task.

The study employed a double-blind design, such that both the experimenters and participants were blind to the stimulation condition (see study design section). Therefore, the first part of the study, *threshold determination*, was implemented for the *sham* condition as well. In the beginning of the study, we had a very high drop-out rate due to participants not feeling any stimulation even when reaching maximum stimulation amplitudes (see **Table 1**). We suspected that this may be due to stimulation at the earlobe (sham) being more difficult to detect than stimulation in the auricle (verum). We thus decided to increase the maximum stimulation amplitude in the *sham* condition to 2000 mV rather than 1000 mV. Fourteen of 40 participants had completed all four visits before this change was implemented and approved by the local ethics committee. The other participants completed all their visits after the approved change.

### Physiological Measurements

Physiological measurements were acquired using an ADInstruments (PowerLab 16/35) high-speed USB 2.0 interface connecting the recorder computer to the ECG electrodes (disposable electrodes, MLA1010B as well as the accompanying linking cables), the respiratory belt (ADInstruments, TN1132/ST), and the blood pressure device. The respiratory belt was connected directly to a Pod (DIN) port on the PowerLab interface. Blood pressure was measured using a non-invasive dual finger cuff system, which allowed recording of a continuous beat-by-beat blood pressure signal (Human NIBP Nano Foundation System). The finger cuffs were alternately active and switched every 15 minutes to prevent participants from feeling too uncomfortable. The computer had the accompanying software (LabChart8 and LabChart Pro Modules) installed, which was used to monitor and record the physiological signals and the paVNS stimulation amplitudes.

In the first part of the stimulation task (**Figure 1**), participants’ baseline physiological signals were measured (*physio 1*) for 15 minutes before receiving any paVNS. This was followed by the adaptive stimulation procedures described above (see **Figure 1** for this as well). Physiological signals were also acquired after a 30-min break that took place just after the adaptive procedures (*physio 2*), after the first constant stimulation session (*physio 3*), and after the last constant stimulation session (*physio 4*). In the analysis plan, we preregistered analyses related to *physio 1* and *physio 4.* These analyses are reported here.

All the physiological signals were smoothed with a Savitzky-Golay binomial filter (Awal et al., 2011; Grund et al., 2022; Hargittai, 2005; Savitzky, A.; Golay, 1964) within LabChart and peaks were detected using LabChart’s built-in algorithm. Based on markers indicating the start of each task, the smoothed physiological data for *physio 1* (first block before stimulation) and *physio 4* (last block after all stimulations) were cut and saved, then manually checked for peak-detection errors. All adjustments were documented (shared on request). All peaks that remained unidentified or misidentified were manually marked and corrected using a custom-built function in MATLAB (see the analysis code here: https://gitlab.ethz.ch/tnu/code/wellsteinetal_pvns_physio_analysis).

### ECG Analysis

The ECG data was filtered using a Butterworth bandpass filter with 0.5 and 45Hz cutoffs in MATLAB (Laborde et al., 2017). Heart rate (HR) and heart rate variability (HRV) were computed based on the preprocessed signal and identified peaks. HRV was operationalized as the root mean square of successive differences (RMSSD) of the ECG R-Peaks based on recommendations by (Malik, 1996; Ciccone et al., 2017). RMSSD denotes fast changes in HRV, associated with the fast parasympathetic modulation of HR and was computed in MATLAB using the following equation:

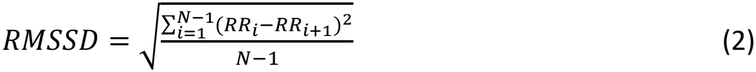

In Eq 2 *RR_i_* corresponds to the time between two consecutive R-peaks of the *i-*th interval and *N* denotes the total number of intervals.

### Respiratory Analysis

The respiratory signal exhibits two types of variability: (i) variability of the respiratory rate (RV-RR) and (ii) variability of the tidal volume (RV-Vt; Vlemincx et al., 2010, 2012). For RV-RR, we computed the autocorrelation (using the autocorr.m function in MATLAB) of the extracted peak times, and for RV-Vt, we used the respiratory depth measure as an approximation to ventilation.

Respiratory depth relates to the difference between the highest and lowest point (in mV) of the signal per respiratory cycle. In order to calculate this index, we extracted the respiration peaks and the minimum value between peaks of the low-pass-filtered respiratory signal (1.4Hz; Charlton et al., 2018). We then averaged the absolute differences between each minimum and the following peak.

### Blood Pressure Analysis

Finger pressure data was filtered using a high-pass filter with a cutoff frequency of 0.5 Hz in MATLAB (Park et al., 2022). We calculated the average across all amplitudes of each systolic blood pressure peak and computed short-term peak-to-peak blood pressure variability as represented by the coefficient of variation (CV; Hernandez & Chang, 2023; Kinoshita et al., 2022). The CV is defined as the standard deviation divided by the mean times 100.

### Data Exclusion

Participants who had more than 30% of respiratory signal flatlining (i.e., out of range due to the respiratory belt becoming loose) were excluded from analyses involving respiratory indices. Participants whose data involved manual intervention (i.e. errors in peak detection that had to be adjusted manually) for more than 50% of peaks were excluded from analyses. Based on these predefined criteria (see analysis plan time stamped before the end of data acquisition: https://zenodo.org/records/7956074; (Wellstein et al., 2023), two participants were excluded from analyses involving respiratory indices and one of which was also excluded from all other physiological data analyses. Thus, all analyses involving physiological data are based on 38 or 39 participants, respectively.

### Statistical Analysis

All statistical analyses were conducted in JASP (Version 0.99.0) using Bayesian methods (JASP Team, 2026). In each analysis, the posterior model probabilities of all candidate models and Bayes factors for pairwise comparisons were evaluated. We prespecified a Bayes factor (BF) > 10 to be considered as providing strong evidence for one model relative to another. Assumptions were tested using Q-Q plots to examine whether the model’s residuals are normally distributed. When this was not the case, data were log-transformed.

We conducted Bayesian repeated measures Analyses of (Co-) Variance (rmAN(C)OVA) using a multivariate Cauchy prior (scaling factor r=0.5) and Bayesian t-tests using the default Cauchy prior (scaling factor r= 0.707). Whenever model comparison did not favour the null model, the related post-hoc pairwise tests were conducted. These post-hoc tests report posterior odds, which have been corrected for multiple testing by calibrating the prior probabilities such that the overall probability of no effect is fixed to 0.5 (Westfall, Johnson, & Utts, 1997). Individual Bayes-Factors (BFs) are also reported for each of these t-test comparisons, however, these BFs are uncorrected (BF_10,U_).

When model comparison favours the alternative model, we report BF_10_. When model comparison favours the null model, we report BF_01_, the inverse of BF_10_, quantifying the evidence for the absence of an effect. In addition, we report model-averaged R^2^ and 95% credible intervals.

All analyses were preregistered in a time-stamped analysis plan (https://zenodo.org/records/7956074; (Wellstein et al., 2023) and the analysis code can be found here: https://gitlab.ethz.ch/tnu/code/wellsteinetal_pvns_physio_analysis. We tested the following hypotheses:

#### H1: Detection Thresholds (DTs) determined in the active sham condition were different than DTs determined in the verum conditions

(Analysis plan RQ01).

To investigate this, we conducted the following Bayesian paired-samples t-tests:

- mainDTs in sham stimulation vs. mainDTs in first verum stimulation visit
- mainDTs in sham stimulation vs. mainDTs in second verum stimulation visit
- mainDTs in sham stimulation vs. mainDTs in third verum stimulation visit

This allowed us to compare the evidence for (i) the null model (M0: mainDTs determined in the sham condition were the same as main DTs determined in each verum stimulation visit) and (ii) the effect of the verum stimulation visit model (M1: main DTs determined in the sham condition were different than main DTs determined in any verum stimulation visit).

#### H2: Stimulation Repetition across visits had no influence on main stimulation DTs determined in the verum conditions

(Analysis Plan RQ02).

Our analysis of this hypothesis deviated from the analysis plan. This is because the analysis plan specified both the staircase sequence and stimulation repetition as separate repeated-measures factors. However, this data matrix would not be fully specified, as for each stimulation repetition factor, we only have a DT for either case of the staircase sequence. The full matrix with two repeated measures factors would only have been possible if we had presented participants with both staircase sequences (i.e. first simpleUp then simpleDown, then first simpleDown followed by simpleUp) in the same visit.

Since the staircase sequence was balanced across visits, we decided to test the stimulation repetition effect across visits only. To test whether stimulation repetition had an influence on the DTs determined by the staircase using a Bayesian repeated measures Analysis of Co-Variance (rmANCOVA) with the factor “stimulation condition” and the following levels: “first verum visit”, “second verum visit”, “third verum visit”.

The dependent variable was the main DT in mV. Age and gender were entered as covariates of no interest and added to the null model. We thus compared the evidence for (i) the null model (M0: main DTs were similar in all verum stimulation visits), (ii) the main effect of stimulation visit model (M1: main DTs were different between the verum stimulation visits), and (iii) the interaction between verum stimulation visit and gender model (M2: the effect of stimulation visit on main DTs was different as a function of gender).

#### H3: Stimulation in the verum conditions had a different effect on physiological outcomes compared to the active sham condition

(Analysis Plan RQ05).

We conducted Bayesian rmANCOVAs to test this hypothesis. The dependent variables were the following physiological indices acquired during *physio 4*:

- heart rate (HR)
- heart rate variability (HRV) using RMSSD
- respiratory rate
- respiratory depth
- respiratory variability of the respiratory rate (RV-RR)
- respiratory variability of the tidal volume (RV-Vt)
- average systolic blood pressure
- blood pressure variability (coefficient of variation)

We compared the evidence for (i) the null model (M0: physiological outcomes were similar in all stimulation conditions, including sham), (ii) the main effect of stimulation condition model (M1: physiological outcomes were different between any of the stimulation conditions, including sham), and (iii) the interaction between stimulation condition and gender model (M2: the effect of stimulation condition on physiological outcomes was different as a function of gender).

The baseline physiological measure (*physio 1)* and the variables age and gender were included in the null model (M0) as covariates of no interest (i.e., included to account for variance but not the focus of inference).

To characterise within-session changes in physiological outcomes independent of stimulation condition, we additionally conducted post-hoc Bayesian rmANCOVAs with time (baseline - physio 1 vs. post-stimulation - physio 4) and stimulation condition as factors, with age, gender, and participant as covariates. These analyses were not pre-registered.

#### H4: Participants did not notice whether they were in the sham, above-, below- or at-DT visit

(Analysis Plan RQ06).

Using Bayesian contingency tables, we tested the following two models: the null model (M0: Overall, participants were not able to identify the stimulation type they were in on a given visit) and the stimulation type model (M1: Overall, participants were able to identify which stimulation type they were in on a given visit).

We also tested additional (post-hoc) hypotheses that were not pre-registered in our analysis plan:

#### H5: The stimulation amplitudes were different as intended between the different verum stimulation conditions

We conducted Bayesian rmAN(C)OVAs to test this hypothesis. Age and gender were entered as covariates of no interest and added to the null model. This allows us to compare the evidence for (i) the null model (M0: stimulation amplitudes were similar in all verum stimulation conditions) and (ii) the main effect of stimulation condition model (M1: stimulation amplitudes were different between the stimulation conditions), and (iii) the interaction between stimulation condition and gender model (M2: stimulation amplitudes were different between the stimulation conditions and this varied as a function of gender).

#### H6: There was an effect of absolute paVNS stimulation amplitudes on physiological outcome measures

We conducted Bayesian linear regressions to test this hypothesis with the physiological outcomes in physio 4 of each verum stimulation visit as a dependent variable, the stimulation amplitudes of that visit as the predictor, and the baseline physiological outcomes (physio 1), gender and age as a covariate of no interest, which lead to the following model: physio 4 ∼ physio 1 + Amplitude × Gender + Age + Participant (random).

We also tested whether there was an effect of time or an interaction of time × condition in additional exploratory (non-preregistered) Bayesian rmANCOVAs testing the null model (M0), the effect of time model (M1), and the effect of time and condition interaction model (M2).

## RESULTS

### Difference between verum and sham main detection thresholds (main DTs, H1)

Bayesian paired-samples t-tests between the sham stimulation condition and each verum stimulation visit revealed evidence that main DTs in the sham condition were higher than in the verum stimulation visits with BF_10_>6.488x10^+6^ and effect sizes ranging from δ=1.184 (CI_95%_ = {0.774,1.604} to δ=1.246 (CI_95%_ = {0.827,1.676}). Considering that maximum stimulation amplitudes were much higher in the sham condition (2000 mV) than in the verum stimulation visits (1000 mV), we conducted the same analyses with the participants whose DTs remained below 1000 mV in the sham condition. This analysis revealed the same effect of condition for all comparisons with BF_10_>3’566 and effect sizes ranging from δ=0.988 (CI_95%_ = {0.537,1.472} to δ=1.071 (CI_95%_ = {0.598,1.559}). See **Table 2** for descriptive statistics.

**Table 2.** Descriptive statistics of main Detection Thresholds (DTs) across all conditions.

|  | **All participants (*N=*40)** |  |  |
|  | Mean in mV *[mA estimate]* | Standard Deviation in mV *[mA estimate]* | Coefficient of Variation |
|---|---|---|---|
| Sham condition | 857.6 mV *[~ 0.17152 mA]* | 322.1 mV *[~ 0.06442 mA]* | 0.376 |
| 1<sup>st</sup> verum condition | 379.8 mV *[~ 0.07596 mA]* | 169.0 mV *[~ 0.06442 mA]* | 0.445 |
| 2<sup>nd</sup> verum condition | 374.0 mV *[~ 0.0748 mA]* | 168.7 mV *[~ 0.0338 mA]* | 0.451 |
| 3<sup>rd</sup> verum condition | 393.2 mV *[~ 0.07864 mA]* | 153.4 mV *[~ 0.03068 mA]* | 0.390 |
|  | **Participants with detection thresholds < 1000 mV (*N=*28)** |  |  |
|  | Mean in mV *[mA estimate]* | Standard Deviation in mV *[mA estimate]* | Coefficient of Variation |
| Sham condition | 698.2 mV *[~ 0.13964 mA]* | 196.5 mV *[~ 0.0393 mA]* | 0.281 |
| 1<sup>st</sup> verum condition | 384.4 mV *[~ 0.07688 mA]* | 179.7 mV *[~ 0.03594 mA]* | 0.467 |
| 2<sup>nd</sup> verum condition | 377.1 mV *[~ 0.07596 mA]* | 167.3 mV *[~ 0.03346mA]* | 0.444 |
| 3<sup>rd</sup> verum condition | 412.8 mV *[~ 0.07542 mA]* | 163.9 mV *[~ 0.03278 mA]* | 0.397 |

Participants’ detection thresholds (DTs) in all study visits in mV. The estimates in mA are based on (Kaniusas et al., 2020) and assume 5kΩ resistance of the tissue around the needle electrodes.
Descriptive statistics are shown for all participants as well as a subset of participants whose detection thresholds did not surpass the maximum verum stimulation amplitude of 1000mV. This was because the maximum stimulation amplitude was 2000mV in the sham condition.

### Effect of stimulation repetition on main detection thresholds (main DTs, H2)

Stimulation repetition did not have an effect on the determined main DTs with BF_01_=10.177 in favour of the null model (M0) compared to the stimulation repetition model (M1) and BF_01_=40.096 in favour of the null model (M0) compared to the stimulation repetition and gender interaction model (M2). The model-averaged effect size for the full model was moderate with *R^2^=*0.328 (CI_95%_ = {0.230,0.421}).

### Physiological outcomes after paVNS protocol (H3)

We conducted one Bayesian rmANCOVA model per physiological measure, including heart rate (HR), heart rate variability (HRV), respiration depth, correlated respiratory variability of the respiratory cycles (RV-RR) and of the approximate tidal volume (RV-Vt), as well as average systolic beat-to-beat blood pressure and beat-to-beat blood pressure variability (BPV). Here we report results from N=39 participants for cardiac and finger pressure data, and from N=38 participants for respiratory data. For all physiological outcomes, the evidence for the null model (M0) exceeded the evidence for the stimulation condition (M1) and the stimulation condition and gender interaction (M2) model. See **Figure 3** for an overview of the physiological response variables.

**Figure 3.**
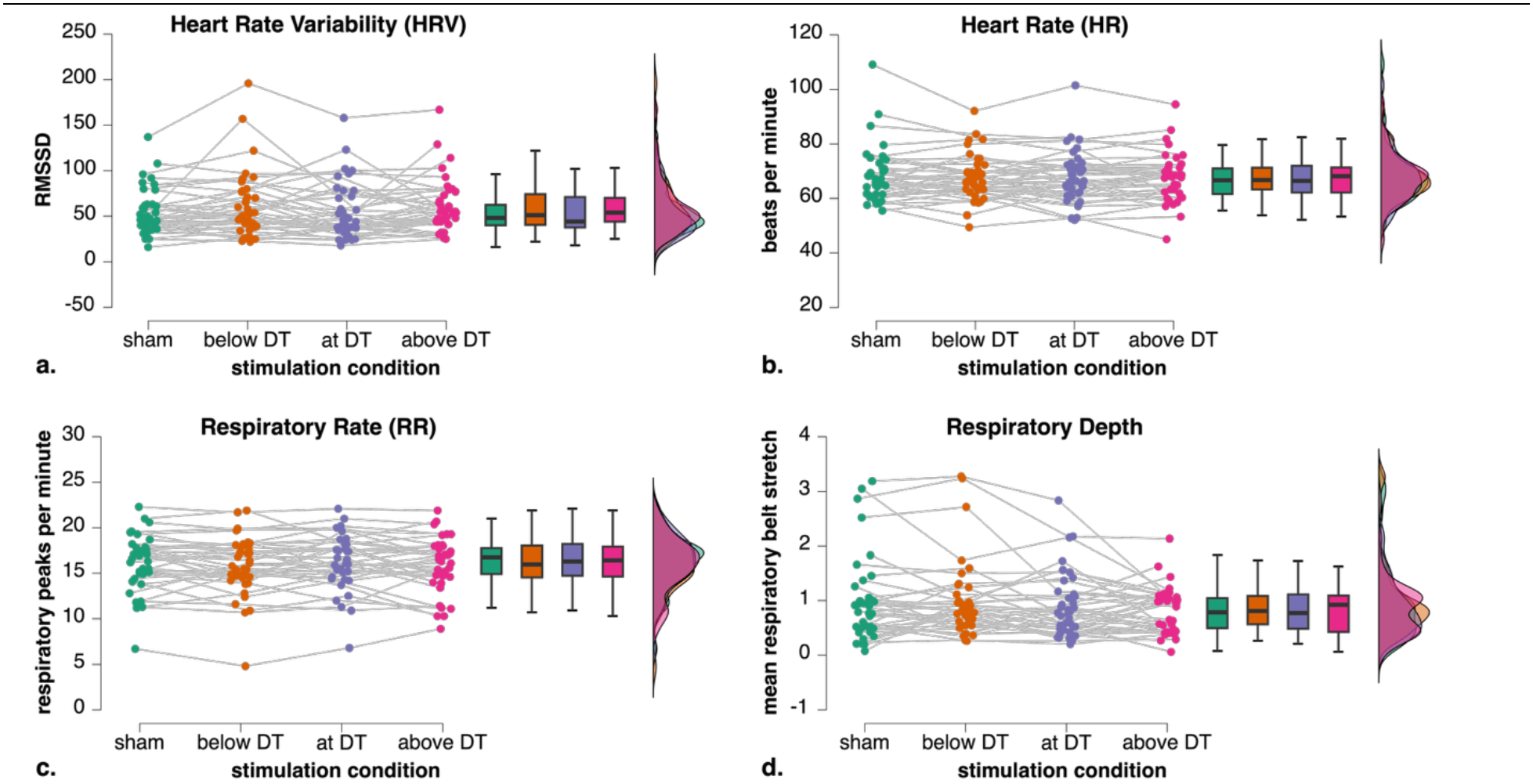
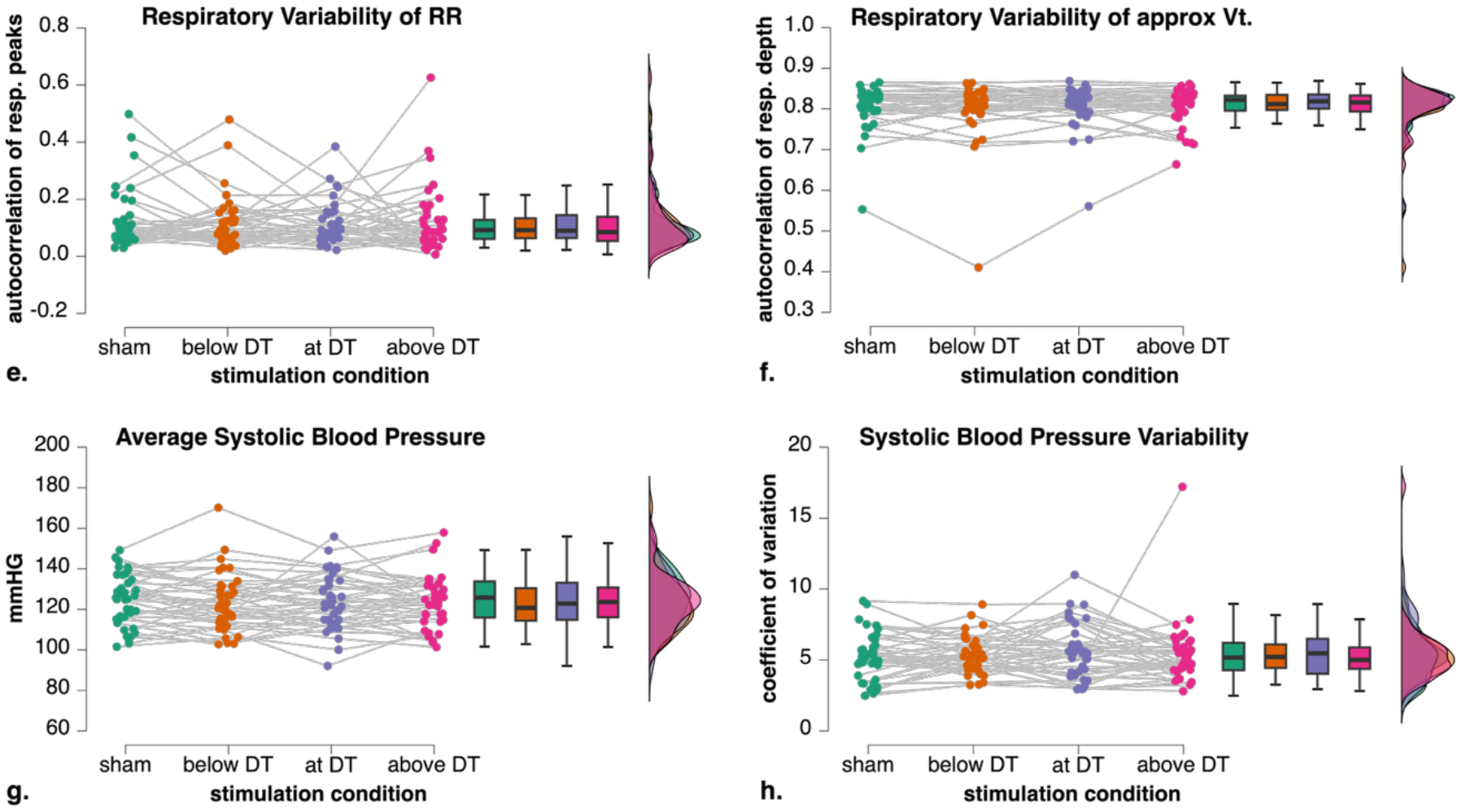
Raincloud plots of physiological response data across all stimulation conditions. Cardiac and finger pressure data were analyzed for 39 participants and respiratory data was analyzed for 38 participants (based on our predefined exclusion criteria for data analysis). The evidence was in favor of the null model for all variables. Participants who presented as outliers were re-examined for potential errors in peak-detection. Since no errors could be detected, we deemed the data as valid and did not remove these participants from our analyses. **a.** Heart Rate Variability was assessed using the root mean square of successive differences (RMSSD) of the ECG R-peaks. **b.** Heart Rate was assessed as number of R-peaks per minute. **c.** Respiratory Rate was assessed by detecting respiratory peaks (after inhalation) and counting the number of these peaks per minute. **d.** Respiratory Depth was assessed by identifying the respiratory peaks (maxima) and then deducting the minimum in the respiratory signal after each peak thus rendering us with a measure of the difference in respiratory belt stretch between each inspiration (peaks) and expiration (minima). **e.** Correlated Variability of the Respiratory Rate is represented by the autocorrelation of the respiratory peaks. **f.** Correlated Variability of Ventilation is represented by the autocorrelation of the respiratory depths as computed in d. **g.** Average systolic blood pressure is the average over all systolic blood pressure peaks. **h.** Blood pressure variability is assessed using the coefficient of variation and defined as the standard deviation divided by the mean times 100.

As illustrated in **Figure 3**, the Bayesian rmANCOVA demonstrated evidence for the null model, we thus report the BF_01_ here (instead of BF_10_) to quantify the evidence for the null hypothesis. For almost all cardio-respiratory outcomes except for HRV and respiratory depth, the evidence for the absence of a stimulation condition effect was strong, with BF_01_ ranging from 19.09 to 21.90 in favor of the null model (M0) vs M1 and from 21.04 to 170.92 in favor of M0 vs M2. Posterior model odds for M0, i.e. the likelihood of M0 representing the data compared to all other models, ranged from 20.04 to 38.826 for these outcomes (**Table 3**).

**Table 3.** Effect of Stimulation Condition on Physiological Measures Model Comparisons using Bayesian rmANCOVAs.

| **Effect of Stimulation Condition on HRV (RMSSD)** |  |  |  |  |  |  |  |
| Models | P(M) | P(M\|data) | Posterior Model Odds | BF<sub>01</sub> | error % | R<sup>2</sup> | 95%-Credible Interval |
|---|---|---|---|---|---|---|---|
| **M0**: Null Model | 0.333 | 0.785 | 7.296 | 1.000 |  | 0.549* | 0.256, 0.760* |
| **M1**: Stimulation-Condition Effect Model | 0.333 | 0.193 | 0.478 | 4.067 | 2.667 | 0.732 | 0.668, 0.778 |
| **M2**: Stimulation-Condition + Stimulation-Condition Effect\*Gender Model | 0.333 | 0.022 | 0.045 | 35.424 | 8.359 | 0.734 | 0.671, 0.776 |
| **Effect of Stimulation Condition on Heart Rate (HR)** |  |  |  |  |  |  |  |
| Models | P(M) | P(M\|data) | Posterior Model Odds | BF<sub>01</sub> | error % | R<sup>2</sup> | 95%-Credible Interval |
| **M0**: Null Model | 0.333 | 0.909 | 20.040 | 1.000 |  | 0.694* | 0.238, 0.845* |
| **M1**: Stimulation-Condition Effect Model | 0.333 | 0.048 | 0.100 | 19.130 | 4.708 | 0.824 | 0.790, 0.848 |
| **M2**: Stimulation-Condition + Stimulation-Condition Effect\*Gender Model | 0.333 | 0.043 | 0.090 | 21.042 | 5.717 | 0.824 | 0.792, 0.850 |
| **Effect of Stimulation Condition on Respiratory Rate** |  |  |  |  |  |  |  |
| Models | P(M) | P(M\|data) | Posterior Model Odds | BF<sub>01</sub> | error % | R<sup>2</sup> | 95%-Credible Interval |
| **M0**: Null Model | 0.333 | 0.720 | 5.152 | 1.000 |  | 0.663* | 0.256, 0.806* |
| **M1**: Stimulation-Condition Effect Model | 0.333 | 0.054 | 0.114 | 13.35 | 3.192 | 0.776 | 0.727, 0.813 |
| **M2**: Stimulation-Condition + Stimulation-Condition Effect\*Gender Model | 0.333 | 0.226 | 0.583 | 3.192 | 3.259 | 0.776 | 0.727, 0.811 |
| **Effect of Stimulation Condition on Respiratory Depth** |  |  |  |  |  |  |  |
| Models | P(M) | P(M\|data) | Posterior Model Odds | BF<sub>01</sub> | error % | R<sup>2</sup> | 95%-Credible Interval |
| **M0**: Null Model | 0.333 | 0.554 | 2.486 | 1.000 |  | 0.571* | 0.209, 0.735* |
| **M1**: Stimulation-Condition Effect Model | 0.333 | 0.182 | 0.446 | 3.041 | 5.325 | 0.655 | 0.573, 0.713 |
| **M2**: Stimulation-Condition + Stimulation-Condition Effect\*Gender Model | 0.333 | 0.264 | 0.716 | 2.102 | 6.592 | 0.657 | 0.580, 0.713 |
| **Effect of Stimulation Condition on Respiratory Variability of RR** |  |  |  |  |  |  |  |
| Models | P(M) | P(M\|data) | Posterior Model Odds | BF<sub>01</sub> | error % | R<sup>2</sup> | 95%-Credible Interval |
| **M0**: Null Model | 0.333 | 0.951 | 38.83 | 1.000 |  | 0.378* | 0.247, 0.491* |
| **M1**: Stimulation-Condition Effect Model | 0.333 | 0.043 | 0.091 | 21.900 | 10.76 | 0.349 | 0.242, 0.444 |
| **M2**: Stimulation-Condition + Stimulation-Condition Effect\*Gender Model | 0.333 | 0.006 | 0.011 | 170.92 | 12.47 | 0.359 | 0.256, 0.451 |
| **Effect of Stimulation Condition on Respiratory Variability of Vt** |  |  |  |  |  |  |  |
| Models | P(M) | P(M\|data) | Posterior Model Odds | BF<sub>01</sub> | error % | R<sup>2</sup> | 95%-Credible Interval |
| **M0**: Null Model | 0.333 | 0.689 | 4.433 | 1.000 |  | 0.502* | 0.496, 0.535* |
| **M1**: Stimulation-Condition Effect Model | 0.333 | 0.045 | 0.094 | 15.420 | 6.936 | 0.772 | 0.723, 0.807 |
| **M2**: Stimulation-Condition + Stimulation-Condition Effect\*Gender Model | 0.333 | 0.266 | 0.726 | 2.588 | 7.535 | 0.773 | 0.728, 0.808 |
| **Effect of Stimulation Condition on average finger pressure** |  |  |  |  |  |  |  |
| Models | P(M) | P(M\|data) | Posterior Model Odds | BF<sub>01</sub> | error % | R<sup>2</sup> | 95%-Credible Interval |
| **M0**: Null Model | 0.333 | 0.943 | 32.783 | 1.000 |  | 0.570* | 0.234, 0.752* |
| **M1**: Stimulation-Condition Effect Model | 0.333 | 0.049 | 0.104 | 19.093 | 2.732 | 0.688 | 0.623, 0.738 |
| **M2**: Stimulation-Condition + Stimulation-Condition Effect\*Gender Model | 0.333 | 0.008 | 0.016 | 115.844 | 3.559 | 0.690 | 0.622, 0.738 |
| **Effect of Stimulation Condition on average finger pressure variability** |  |  |  |  |  |  |  |
| Models | P(M) | P(M\|data) | Posterior Model Odds | BF<sub>01</sub> | error % | R<sup>2</sup> | 95%-Credible Interval |
| **M0**: Null Model | 0.333 | 0.909 | 19.940 | 1.000 |  | 0.386* | 0.236, 0.519* |
| **M1**: Stimulation-Condition Effect Model | 0.333 | 0.050 | 0.104 | 18.323 | 3.245 | 0.380 | 0.272, 0.477 |
| **M2**: Stimulation-Condition + Stimulation-Condition Effect\*Gender Model | 0.333 | 0.042 | 0.087 | 21.871 | 1.375 | 0.385 | 0.279, 0.483 |

The model describing the data best is presented in the top row. All models are compared to the best model. P(M) = Prior model probability; P(M\|data) = posterior model probability; Posterior Model Odds, BF<sub>01</sub> = Bayes Factor quantifying evidence for the null model compared to the model in the respective row. R<sup>2</sup> represents the effect size. In the first row, which relates to the null model labeled with \* the model averaged effect size is shown, in the following rows the effect size of the model in the respective row is shown.
All models include gender, age, participant, and each visit’s respective physiological measure at baseline as well as random slopes for all repeated measures factors.

For HRV (RMSSD) the evidence was moderately in favor of the null model. The comparison of M0 to M1, for HRV yielded BF_01_=4.067, which falls below our pre-specified threshold of 10 but constitutes moderate evidence for the null on the Jeffreys scale. The comparison of M0 to M2 was stronger, with BF_01_=35.424 indicating that a stimulation condition effect modulated by gender was strongly disfavored compared to the null model.

For respiratory depth, the evidence was weak to moderate with a BF_01_ of 3.041 for M0 vs M1 and 2.102 for M0 vs M2. These values are near the boundary of the Jeffreys scale and should be interpreted cautiously – they do not constitute strong evidence for the null for these specific outcomes.

Overall, evidence for the absence of a stimulation condition effect was strong for cardiac, respiratory rate and variability outcomes as well as blood pressure outcomes. It was moderate for HRV, and weak to moderate for respiratory depth. Overall, the models had medium to large effect sizes, with model averaged posterior *R*^2^ for all the models ranging between *R*^2^=0.378 and *R*^2^=0.694 (see **Table 3** and Figure A1 in the appendix for the posterior density plots).

Independently of stimulation condition, several physiological measures showed systematic changes between the baseline and post-stimulation blocks (**Table 4**). Heart rate decreased by approximately 7 bpm across all conditions (BF_10_ > 100), while HRV increased by approximately 7 to 10 ms (BF_10_> 100). Average systolic blood pressure increased by approximately 10 mmHg across all conditions including active sham (BF_10_ > 100). Respiratory measures did not show consistent time-related changes. Crucially, these changes were uniform across all four conditions, further confirming the absence of a stimulation-specific effect. The source of the cardiovascular changes is not directly testable from this data. Plausible candidates include habituation to the needle procedure, cumulative rest over the session, or slow postural cardiovascular drift during prolonged seated immobility.

**Table 4.** Descriptive data of all physiological outcome measures.

|  |  | ***physio1*** |  | ***physio4*** |  |
|  |  | Mean *[sd]* | Coefficient of Variation | Mean *[sd]* | Coefficient of Variation |
|---|---|---|---|---|---|
| **Heart Rate (HR)** in *beats per minute* | sham | 73.35 *[12.47]* | 0.170 | 68.51 *[10.10]* <sup>t</sup>\*\*\* | 0.147 |
|  | belowDT | 72.15 *[11.76]* | 0.163 | 67.85 *[8.40]* <sup>t</sup>\*\*\* | 0.124 |
|  | atDT | 72.00 *[11.52]* | 0.160 | 67.77 *[9.48]* <sup>t</sup>\*\*\* | 0.140 |
|  | aboveDT | 71.89 *[11.37]* | 0.158 | 67.60 *[8.94]* <sup>t</sup>\*\*\* | 0.132 |
| **Heart Rate Variability** (HRV) *RMSSD* | sham | 47.82 *[22.18]* | 0.464 | 54.82 *[25.01]* <sup>t</sup>\*\*\* | 0.456 |
|  | belowDT | 49.95 *[27.27]* | 0.546 | 61.08 *[35.96]* <sup>t</sup>\*\*\* | 0.589 |
|  | atDT | 49.41 *[28.67]* | 0.580 | 55.21 *[30.43]* <sup>t</sup>\*\*\* | 0.551 |
|  | aboveDT | 49.41 *[27.46]* | 0.556 | 60.08 *[29.55]* <sup>t</sup>\*\*\* | 0.492 |
| **Respiratory rate** (RR) in *peaks per minute* | sham | 15.92 *[3.19]* | 0.200 | 16.17 *[3.07]* <sup>***0***</sup> | 0.190 |
|  | belowDT | 16.25 *[3.23]* | 0.199 | 15.9 *[3.27]* <sup>***0***</sup> | 0.205 |
|  | atDT | 15.69 *[3.48]* | 0.221 | 16.28 *[3.06]* | 0.188 |
|  | aboveDT | 15.69 *[3.24]* | 0.206 | 15.9 *[3.04]* <sup>***0***</sup> | 0.191 |
| **Respiratory Depth** (respDepth) in *max respiratory belt stretch* | sham | 0.83 *[0.68]* | 0.821 | 0.97 *[0.79]* <sup>t</sup>\* | 0.809 |
|  | belowDT | 0.78 *[0.54]* | 0.702 | 0.99 *[0.71]* <sup>t</sup>\* | 0.715 |
|  | atDT | 0.80 *[0.64]* | 0.806 | 0.90 *[0.59]* <sup>t</sup>\* | 0.662 |
|  | aboveDT | 0.82 *[0.58]* | 0.717 | 0.81 *[0.43]* <sup>t</sup>\* | 0.531 |
| **Respiratory Variability of the Respiratory Rate** (RV-RR) *autocorrelation* | sham | 0.13 *[0.10]* | 0.805 | 0.12 *[0.11]* <sup>***00***</sup> | 0.849 |
|  | belowDT | 0.14 *[0.12]* | 0.895 | 0.12 *[0.09]* <sup>***00***</sup> | 0.798 |
|  | atDT | 0.14 *[0.09]* | 0.699 | 0.11 *[0.08]* <sup>***00***</sup> | 0.681 |
|  | aboveDT | 0.12 *[0.06]* | 0.558 | 0.12 *[0.12]* <sup>***00***</sup> | 0.990 |
| **Respiratory Variability of approximate tidal volume** (RV-Vt) *autocorrelation* | sham | 0.80 *[0.07]* | 0.089 | 0.80 *[0.05]* <sup>***0***</sup> | 0.067 |
|  | belowDT | 0.80 *[0.06]* | 0.080 | 0.80 *[0.07]* <sup>***0***</sup> | 0.093 |
|  | atDT | 0.79 *[0.08]* | 0.100 | 0.81 *[0.05]* <sup>***0***</sup> | 0.065 |
|  | aboveDT | 0.80 *[0.06]* | 0.069 | 0.80 *[0.04]* <sup>***0***</sup> | 0.056 |
| **Average Systolic Blood Pressure** (avBP) | sham | 113.08 *[13.25]* | 0.117 | 124.89 *[12.44]* <sup>t</sup>\*\*\* | 0.100 |
|  | belowDT | 113.39 *[14.44]* | 0.127 | 123.21 *[14.05]* <sup>t</sup>\*\*\* | 0.114 |
|  | atDT | 114.85 *[16.99]* | 0.148 | 123.53 *[13.43]* <sup>t</sup>\*\*\* | 0.109 |
|  | aboveDT | 111.55 *[12.30]* | 0.110 | 123.67 *[12.75]* <sup>t</sup>\*\*\* | 0.103 |
| **Blood Pressure Variability** (BPV) with *Coefficient of Variation* | sham | 5.79 *[1.57]* | 0.271 | 5.25 *[1.67]* <sup>t</sup>\* | 0.318 |
|  | belowDT | 6.05 *[1.37]* | 0.226 | 5.34 *[1.29]* <sup>t</sup>\* | 0.241 |
|  | atDT | 5.79 *[1.57]* | 0.271 | 5.60 *[1.96]* <sup>t</sup>\* | 0.350 |
|  | aboveDT | 6.24 *[1.99]* | 0.319 | 5.41 *[2.28]* <sup>t</sup>\* | 0.421 |

Bayesian rmANCOVAs including the factor time (physio 1, physio 4) and stimulation condition (sham, below DT, at DT, above DT) showed that most physiological parameters changed from physio1 to physio4 while there was no difference between stimulation conditions with <sup>t</sup>\* BF<sub>10</sub> >3, <sup>t</sup>\*\* BF<sub>10</sub> >10, and <sup>t</sup>\*\*\* BF<sub>10</sub> >100 for evidence for the time factor.
For some parameters the evidence favoured the null model compared to all other models, indicated here with <sup>**0**</sup> for BF<sub>01</sub> >3, <sup>**00**</sup> BF<sub>01</sub> >10, and <sup>**000**</sup> BF<sub>01</sub> >100.

### Participants did not notice whether they were in the sham, above-, below- or at-threshold visit (H4)

Bayesian contingency table analyses revealed that participants were not able to identify the different conditions when asked in a debriefing at the end of each stimulation visit (see **Figure 4**).

**Figure 4.**
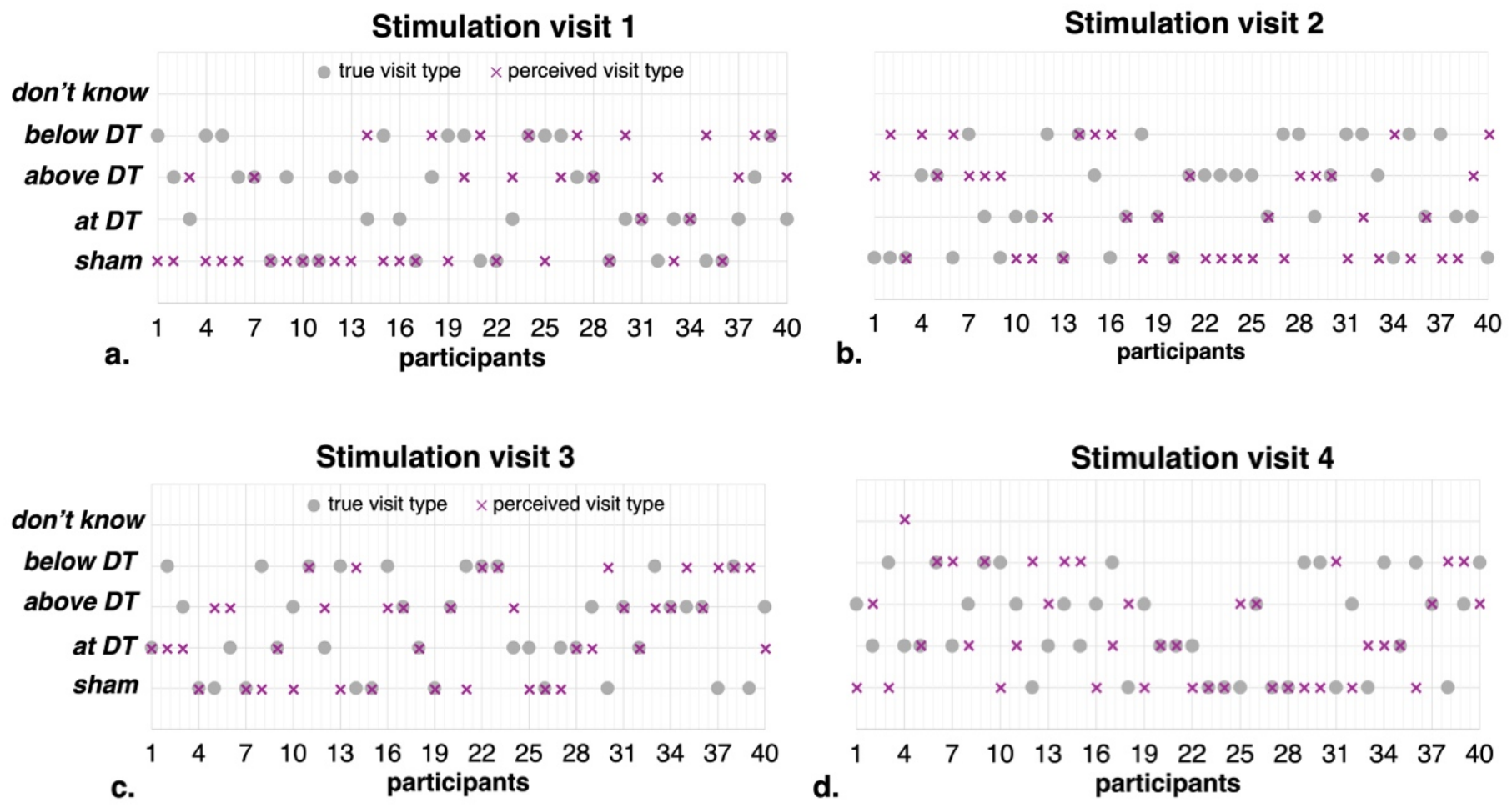
Descriptive plots of participants’ self-reported beliefs regarding what stimulation condition they were in. After each stimulation experiment participants were asked what stimulation condition they may have experienced on that day. They were asked to choose one of the following answer options: “I don’t know”, “Stimulation below detection threshold”, “Stimulation above detection threshold”, “Stimulation at detection threshold”, “Sham stimulation”. Grey dot-markers indicate the true stimulation condition and magenta x-markers represent what the participant answered on the respective visit. Overlapping markers indicate a participant having correctly identified the stimulation condition they had just completed.

Bayesian contingency tables reveal that the distribution of the true stimulation visits and the perceived stimulation visits were different with BF_10_ ranging from 10.38 to 3979 (see full contingency tables A1.1 to A1.4 in the appendix). In other words, the distribution of stimulation visits participants thought they were in did not overlap with the distribution of the actual stimulation visits.

### Stimulation amplitudes were consistent with stimulation visits (H5)

Since the stimulation amplitudes for each stimulation visit were determined based on the measured DT on that particular day, it is possible that the actual stimulation amplitudes were not consistent with the stimulation conditions. In other words, some participants may have received paVNS at lower amplitudes in the *above DT* condition vs. the *at DT* and/or *below DT* conditions. **Figure 5** illustrates the stimulation amplitudes in each condition for every participant, which were overall consistent with the intended verum conditions.

**Figure 5.**
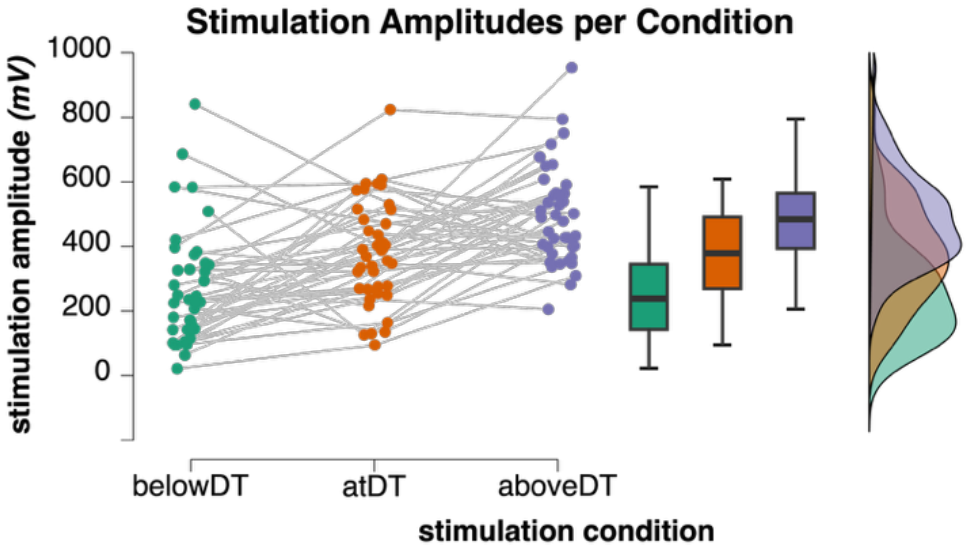
Stimulation amplitudes in the different stimulation conditions. Stimulation amplitudes are reported in mV. The stimulation conditions *below DT* and *above DT* were set to deviate from participants’ DTs by 100mV (i.e. ca 0.02mA assuming tissue resistance of 5kΩ). The data here indicates that most participants’ stimulation amplitudes were relatively different as intended in the different visits.

In short, amplitudes in the *above DT* are on average higher than in the *at DT* condition and amplitudes in the *at DT* condition are on average higher than in the *below DT* condition. The evidence favored the stimulation condition model (M1) in the rmANCOVA with BF_10_>3.789x10^+7^ compared to the null model (M0); model-averaged R^2^=0.465 (CI_95%_ = {0.373,0.548}). The post-hoc tests corroborate the differences between the individual conditions with BF_10,U_>27.83 and posterior odds > 16.35. However, the figure shows that for some individual participants, stimulation amplitudes are lower in the *above DT* condition than in the *at DT* condition. We thus investigated whether stimulation amplitudes (instead of stimulation condition) affected the physiological outcome measures.

### Effect of stimulation amplitudes on physiological variables (H6)

Bayesian linear regressions did not reveal clear evidence for the null model (M0) or for the effect of stimulation amplitude model (M1), with all BFs remaining below 10 (see supplementary material Figure A2 for scatter plots of all physiological outcomes and Table A2 for the results).

The descriptive statistics of both the physiological measures at baseline (physio 1) and after the stimulation protocol (physio 4) listed in **Table 4** indicate that the outcome measures change similarly between physio 1 and physio 4 in all conditions, including the active sham condition.

Exploratory Bayesian rmANCOVAs conducted on the physiological outcomes showed that cardiac and blood pressure outcomes differed between before and after the stimulation, with the exception of BPV, where the evidence did not exceed our predefined threshold of BF>10. Based on post-hoc t-tests, the evidence for the factor time ranged between BF_10,U_ = 94.21 and 1.946x10^23^ and posterior model effect sizes of *R^2^* = 0.380 and *R^2^* = 0.784 (see Figure A3 for posterior *R^2^* density plots). The opposite is the case for the respiratory measures, which did not change after the stimulation protocol; however, only for RV-RR with BF_01_ = 17.281, but with a weak effect size of *R^2^*= 0.254 (CI_95_ = [0.172, 0.332]).

Overall, our analyses show that the physiological changes do not differ as a function of condition or absolute stimulation amplitudes.

## DISCUSSION

We investigated the effect of DT-dependent paVNS amplitudes on cardio-respiratory physiological outcomes using a carefully designed active sham-controlled, within-participant double-blind study. Forty healthy participants completed four separate sessions - once below, at, and above their individual detection thresholds (DTs), respectively, and once in an active sham condition targeting the earlobe. The active sham condition controlled for the somatosensory sensation of electrical stimulation and expectation effects (Kaniusas, et al., 2019; Kaniusas, et al., 2019).

This study was designed to verify whether paVNS could be used as a tool to perturb interoceptive processes with stimulation amplitudes that are barely noticeable and thus have a lower likelihood of interfering with other tasks. That would allow paVNS to be relatively seamlessly integrated in tasks testing mechanistic processes related to interoception and mental health. However, our results showed an absence of evidence for an effect of paVNS compared to active sham on several cardiac and respiratory outcomes. Albeit based on the BFs <10, the study could not determine whether there may be a small effect on HRV or respiratory depth or not. Overall however, most of the evidence supported the absence of an effect on cardio-respiratory outcomes. There are several possible interpretations of this finding, (i) we did not recruit the ABVN with our stimulation protocol, (ii) the active sham stimulation on the earlobe and paVNS at the cymba concha, cavity concha and triangular fossa recruited nerve fibers effecting similar physiological changes, (iii) there are no peripheral effects of aVNS under the chosen stimulation protocol, suggesting that the method is unlikely to be useful for influencing autonomic nervous system activity and peripheral physiology, and/or (iv) the potential to improve the parasympathetic modulation in healthy persons is limited at rest. The last two points would be consistent with the inference-control loop framework of interoception (F. Petzschner et al., 2022): in healthy participants, the brain continuously regulates physiological states to maintain homeostasis, and any peripheral perturbation introduced by aVNS may be actively compensated for at the central level, leaving peripheral measures unchanged. Under this account, null peripheral effects do not preclude meaningful central effects of aVNS.

The first interpretation does not seem likely based on the literature. The stimulation site we used for verum stimulation, the cymba concha, has been shown in previous studies to elicit effects in different domains compared to active sham stimulation on the earlobe (for a review see Butt et al., 2020). The stimulation intensities were around participants’ DTs, in which case the stimulation currents applied should have been low enough to recruit afferent Aβ-fibers (Kaniusas et al., 2019). The pulse width has also been used in aVNS protocols that have successfully elicited effects related to activation of the vagus nerve (e.g., Borges et al., 2021; Shen et al., 2022; Yakunina et al., 2017). The stimulation frequency we used, however, has not been used in previous studies. Available evidence suggests it may be suboptimal. Badran et al., (2018) directly compared stimulation frequencies of 1, 10, and 25 Hz and found that transcutaneous aVNS (taVNS) with 10 Hz produced the most robust changes in HR, with 1 Hz showing the weakest response. Although their study differed from ours regarding the stimulation site, pulse pattern, and the absence of a sham condition, the convergent finding that 1 Hz is the least effective frequency tested cannot be dismissed. This constitutes a genuine limitation: it is possible that our null result partly reflects an insufficient stimulation frequency rather than a true absence of physiological effect.

A second possible explanation for the absence of a condition difference concerns the sham site itself. While neuroimaging studies found that aVNS compared to active sham stimulation on the earlobe lead to brain activity consistent with activation of the ABVN (Frangos et al., 2015; Yakunina et al., 2017), we could not identify any studies using active sham stimulation on the earlobe that found effects on cardio-respiratory parameters but rather the absence of an effect (Borges et al., 2019b, 2019a; Burger et al., 2016). In the above-mentioned studies, the absence of an effect may have been explained by stimulation currents diffusing across the skin from the earlobe to vagally innervated areas because of the surface electrodes used. This was not a concern for our stimulation protocol, as paVNS issues focal currents via needle electrodes that penetrate the skin. However, while we may not have stimulated the VN in our sham condition, we may have stimulated the greater auricular nerve. This is likely since the stimulation currents applied at the earlobe were detectable for participants and the stimulation currents were on average twice as high than the currents issued to the cymba concha with 777.9 mV vs. 286.9 mV.

This explanation is further corroborated by our finding that physiological measures changed uniformly from baseline to post-stimulation across all conditions, including sham. It is thus plausible that the active sham was not physiologically inert: stimulation at the earlobe at detection threshold amplitudes may have recruited the greater auricular nerve, whose posterior branch innervates the lower concha in some, but not all humans and is a sympathetic nerve (Lee et al., 2017; Mercante et al., 2018). If the sham condition itself produced physiological responses via this pathway, verum and sham conditions would produce similar outcomes not because paVNS has no effect, but because the comparison condition was not a true physiological control.

Finally, it is possible that our findings point to a third explanation. Cardiorespiratory parameters may not be a viable marker for aVNS. Although some studies have shown effects of aVNS on HRV and other cardiac measures in healthy participants (e.g. Borges et al., 2019a; Shen et al., 2022; Széles et al., 2021) there are also studies that did not find differential effects between sham and verum stimulation conditions (Borges et al., 2021; De Couck et al., 2017). This is further corroborated by a living Bayesian meta-analysis indicating that there are no considerable effects of aVNS on cardiac measures such as HRV (Wolf et al., 2021). Similarly, inconclusive findings are found in the literature regarding other physiological indices albeit many of the studies considering non-cardiac measures are investigating non-healthy participants (e.g. in patients with hypertension; Berger et al., 2026; Garcia et al., 2022). Overall, this indicates that the selected physiological measures may not serve as ideal markers for the effect of aVNS.

This may be due to physiological processes being indirectly modulated by aVNS by way of aVNS induced ABVN activation signaling to the brain first via parasympathetic afferences connected to brainstem nuclei (Burger et al., 2020; Wolf et al., 2021). Indeed, studies show effects on neural activity based on aVNS (e.g., Fallgatter et al., 2003; Dietrich et al., 2008; Frangos et al., 2015; Ventura-Bort et al., 2018; Yakunina et al., 2018; Sclocco et al., 2019; Alicart et al., 2021; Borgmann et al., 2021; Poppa et al., 2022).

From the brainstem, vagal afferences are thought to signal to the prefrontal cortex, which may then send efferent signals back to the body, influencing cardio-respiratory parameters (Thayer & Lane, 2009). Thus, stimulating afferent connections of the VN in healthy participants may be too nonspecific and may thus not elicit physiological changes. This is plausible given the brain’s role in controlling bodily signals to maintain homeostasis or allostatic control (Sterling, 2012). In other words, when the body is in homeostasis – as is the case with the healthy participants we chose – perturbing a well-functioning brain with aVNS would not induce global changes in the body that persist after the stimulation is over. This can also be shown in classic autonomic testing where in healthy persons at rest, parasympathetic deceleration and sympathetic acceleration can be more easily performed than parasympathetic acceleration and sympathetic deceleration at rest (Malik, 1998). Thus, participants who show clear dysregulation of parasympathetic activity may be better candidates to study effects of aVNS.

In this study, we investigated the effects of DT-dependent paVNS stimulation. Given that we did not elicit any cardiac changes with our DT-dependent paVNS stimulation protocol, it is a safe way to modulate afferent vagus activity, with likely consequences for brain activity (as shown previously, e.g. Borgmann et al., 2021; Warren et al., 2020) or task-based neural processing (Alicart et al., 2021; Camargo et al., 2025; Obst et al., 2020). Given that DT-dependent paVNS did not elicit detectable changes in peripheral autonomic physiology, it is unlikely to cause unwanted cardiovascular side effects when combined with cognitive or perceptual tasks. This makes it a candidate tool for studies examining interoceptive processing at the neural level, where the absence of peripheral confounds is desirable. Future studies should directly test the dose-response relationship of DT-dependent paVNS on neural outcome measures, including cortical evoked responses and task-related modulation of interoceptive processing.

## Limitations

Several limitations of the present study warrant consideration. First, the use of 1 Hz stimulation frequency - which available evidence suggests may be suboptimal for recruiting the ABVN - cannot be excluded as a contributor to the null result. Second, the active sham condition may not have been physiologically inert, as detectable earlobe stimulation could have recruited the greater auricular nerve in some participants, reducing the sensitivity of the verum-versus-sham comparison. Third, the study was conducted exclusively in healthy adults at rest. As argued above, homeostatic regulation in this population may buffer against peripheral effects of aVNS; participants with autonomic dysregulation may show different response profiles. Fourth, the ±100 mV amplitude range around the detection threshold was relatively narrow; whether larger deviations from threshold would produce physiological effects remains untested. Finally, we only preregistered analyses for effects after stimulation and rather than during stimulation. It is possible that our pVNS protocol had some cardio-respiratory effects during stimulation that did not persist afterwards.

## APPENDIX

Complete list of exclusion criteria:

- presence of potentially arrhythmogenic cardiac predisposition (checked by cardiologist
- prior to study inclusion) *[pVNS safety]*
- vagal hypersensitivity (tested at screening by tipping the stimulation area with a Q-tip)
- *[pVNS safety]*
- cardiac diseases *[pVNS safety]*
- myocardial infarction in past 6 months *[pVNS safety]*
- bleeding disorders *[pVNS safety]*
- implanted active medical devices *[pVNS safety]*
- medical conditions related to the metabolic, respiratory, and capillary system *[pVNS safety]*
- numbness or desensitized skin in application area *[pVNS safety]*
- infection or eczema at application area *[pVNS safety]*
- paresthesia at application area *[pVNS safety]*
- permanent ear piercings *[pVNS safety]*
- women: pregnancy and breast feeding *[pVNS safety]*
- inability to refrain from driving a vehicle in the 24h after each experimental visit *[pVNS safety]*
- inability to sit still for a longer period (sneezing, cuffing, itching, trembling, twitching, pain, etc.) *[Quality of pVNS and autonomic measurements]*
- current psychiatric / psychological diseases *[Confounding variable]*
- current physical diseases *[Confounding variable]*
- serious past or present brain disease, brain injury or brain surgery *[Confounding variable]*
- current medication (except hormonal contraceptives) *[Confounding variable]*
- past or present nicotine and/or cannabis abuse (≥ once per week) *[Confounding variable]*
- past or present drug abuse (≥ once per month) *[Confounding variable]*
- consumption of alcohol within 24h before study visit *[Confounding variable]*
- consumption of drugs within 7 days before study visit *[Confounding variable]*
- consumption of pain medication within 7 days before study visit *[Confounding variable]*
- consumption of antibiotics within 7 days before study visit *[Confounding variable]*
- recent vaccination (last 30 days) *[Confounding variable]*
- participation in another study using either pharmacological tools, or stimulation of the brain or nerves within the last 7 days *[Confounding variable]*

**Figure A1.**
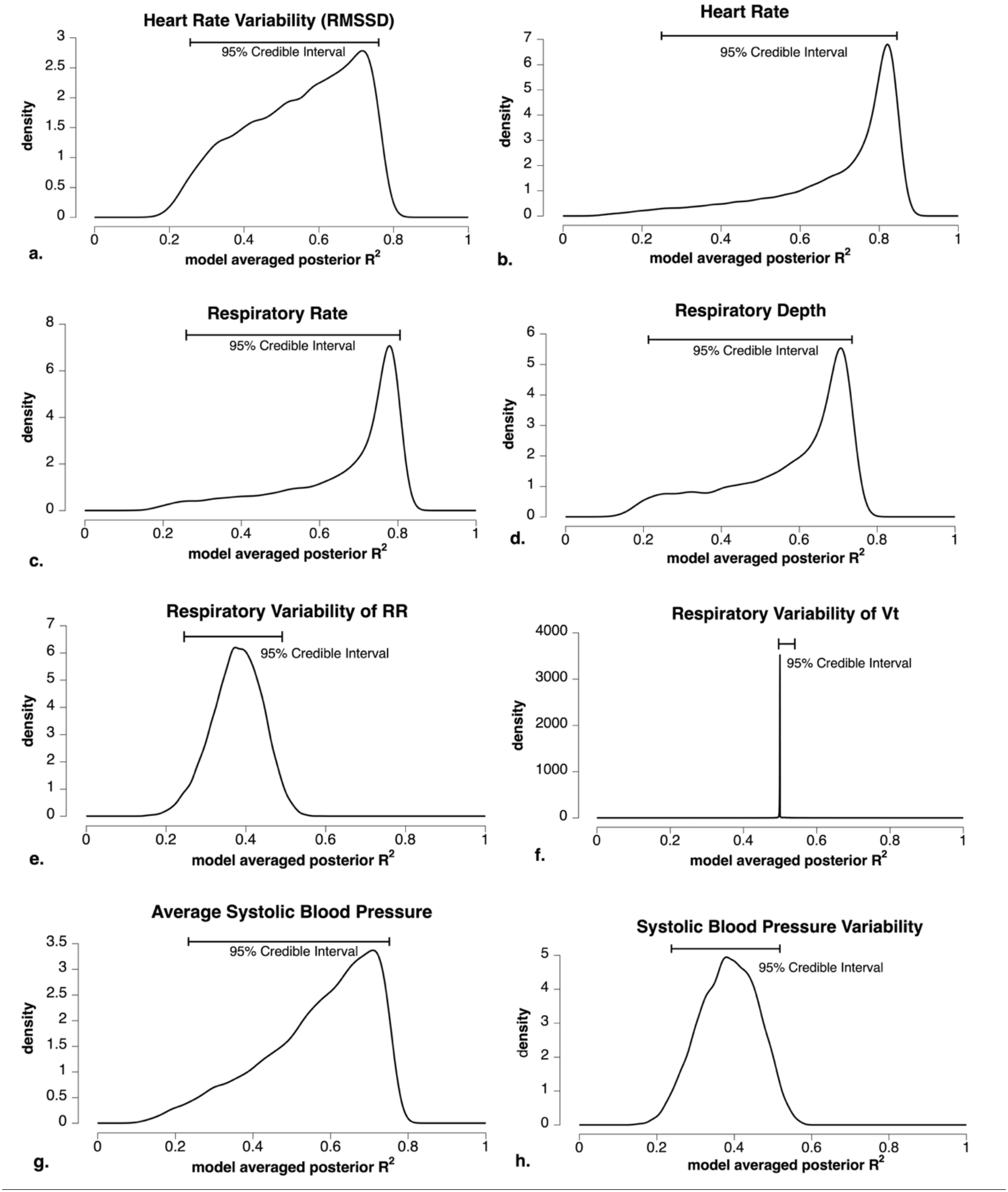
Posterior Densities of model averaged R^2^ for all models tested for Hypothesis 3.

**Table A1.1.** Contingency table of true stimulation conditions vs. the stimulation condition participants believed to be in on visit 1.

|  |  | Participants’ reported stimulation condition visit 1 |  |  |  |  |
| True stimulation condition visit 1 |  | **Below DT** | **Above DT** | **At DT** | **Sham** | Total |
|---|---|---|---|---|---|---|
| **Below DT** | Count | 7.00 | 0.00 | 1.00 | 2.00 | 10.00 |
|  | *% within row* | *70.00 %* | *0.00 %* | *10.00 %* | *20.00 %* | *100.00 %* |
|  | *% of total* | *17.50 %* | *0.00 %* | *2.50 %* | *5.00 %* | *25.00 %* |
| **Above DT** | Count | 2.00 | 2.00 | 4.00 | 2.00 | 10.00 |
|  | *% within row* | *20.00 %* | *20.00 %* | *40.00 %* | *20.00 %* | *100.00 %* |
|  | *% of total* | *5.00 %* | *5.00 %* | *10.00 %* | *5.00 %* | *25.00 %* |
| **At DT** | Count | 5.00 | 0.00 | 2.00 | 3.00 | 10.00 |
|  | *% within row* | *50.00 %* | *0.00 %* | *20.00 %* | *30.00 %* | *100.00 %* |
|  | *% of total* | *12.50 %* | *0.00 %* | *5.00 %* | *7.50 %* | *25.00 %* |
| **Sham** | Count | 6.00 | 0.00 | 2.00 | 2.00 | 10.00 |
|  | *% within row* | *60.00 %* | *0.00 %* | *20.00 %* | *20.00 %* | *100.00 %* |
|  | *% of total* | *15.00 %* | *0.00 %* | *5.00 %* | *5.00 %* | *25.00 %* |
| **Total** | Count | 20.00 | 2.00 | 9.00 | 9.00 | 40.00 |
|  | *% within row* | *50.00 %* | *5.00 %* | *22.50 %* | *22.50 %* | *100.00 %* |
|  | *% of total* | *50.00 %* | *5.00 %* | *22.50 %* | *22.50 %* | *100.00 %* |

Shaded areas highlight the cells where true and reported stimulation conditions overlap.
The Below DT condition was correctly identified in 70% of cases, all other conditions in 20% of cases. The distributions of true and perceived stimulation conditions are different with BF<sub>10</sub>=12.16.

**Table A1.2.** Contingency table of true stimulation conditions vs. the stimulation condition participants believed to be in on visit 2.

|  |  | Participants’ reported stimulation condition visit 2 |  |  |  |  |
| True stimulation condition visit 2 |  | **Below DT** | **Above DT** | **At DT** | **Sham** | Total |
|---|---|---|---|---|---|---|
| **Below DT** | Count | 3.00 | 0.00 | 2.00 | 5.00 | 10.00 |
|  | % within row | 30.00 % | 0.00 % | 20.00 % | 50.00 % | 100.00 % |
|  | % of total | 7.50 % | 0.00 % | 5.00 % | 12.50 % | 25.00 % |
| **Above DT** | Count | 3.00 | 4.00 | 3.00 | 0.00 | 10.00 |
|  | % within row | 30.00 % | 40.00 % | 30.00 % | 0.00 % | 100.00 % |
|  | % of total | 7.50 % | 10.00 % | 7.50 % | 0.00 % | 25.00 % |
| **At DT** | Count | 5.00 | 0.00 | 3.00 | 2.00 | 10.00 |
|  | % within row | 50.00 % | 0.00 % | 30.00 % | 20.00 % | 100.00 % |
|  | % of total | 12.50 % | 0.00 % | 7.50 % | 5.00 % | 25.00 % |
| **Sham** | Count | 5.00 | 2.00 | 2.00 | 1.00 | 10.00 |
|  | % within row | 50.00 % | 20.00 % | 20.00 % | 10.00 % | 100.00 % |
|  | % of total | 12.50 % | 5.00 % | 5.00 % | 2.50 % | 25.00 % |
| **Total** | Count | 16.00 | 6.00 | 10.00 | 8.00 | 40.00 |
|  | % within row | 40.00 % | 15.00 % | 25.00 % | 20.00 % | 100.00 % |
|  |  | Participants’ reported stimulation condition visit 2 |  |  |  |  |
| True stimulation condition visit 2 |  | **Below DT** | **Above DT** | **At DT** | **Sham** | Total |
|  | % of total | 40.00 % | 15.00 % | 25.00 % | 20.00 % | 100.00 % |

Shaded areas highlight the cells where true and reported stimulation conditions overlap.
The Above DT condition was correctly identified in 40% of cases, all other conditions only in 10% of cases. The distributions of true and perceived stimulation conditions are different with BF<sub>10</sub>=378.7.

**Table A1.3.** Contingency table of true stimulation conditions vs. the stimulation condition participants believed to be in on visit 3.

|  |  | Participants’ reported stimulation condition visit 3 |  |  |  |  |
| True stimulation condition visit 3 |  | **Below DT** | **Above DT** | **At DT** | **Sham** | Total |
|---|---|---|---|---|---|---|
| **Below DT** | Count | 5.00 | 0.00 | 1.00 | 4.00 | 10.00 |
|  | % within row | 50.00 % | 0.00 % | 10.00 % | 40.00 % | 100.00 % |
|  | % of total | 12.50 % | 0.00 % | 2.50 % | 10.00 % | 25.00 % |
| **Above DT** | Count | 2.00 | 5.00 | 3.00 | 0.00 | 10.00 |
|  | % within row | 20.00 % | 50.00 % | 30.00 % | 0.00 % | 100.00 % |
|  | % of total | 5.00 % | 12.50 % | 7.50 % | 0.00 % | 25.00 % |
| **At DT** | Count | 1.00 | 3.00 | 5.00 | 1.00 | 10.00 |
|  | % within row | 10.00 % | 30.00 % | 50.00 % | 10.00 % | 100.00 % |
|  | % of total | 2.50 % | 7.50 % | 12.50 % | 2.50 % | 25.00 % |
| **Sham** | Count | 3.00 | 1.00 | 2.00 | 4.00 | 10.00 |
|  | % within row | 30.00 % | 10.00 % | 20.00 % | 40.00 % | 100.00 % |
|  | % of total | 7.50 % | 2.50 % | 5.00 % | 10.00 % | 25.00 % |
| **Total** | Count | 11.00 | 9.00 | 11.00 | 9.00 | 40.00 |
|  | % within row | 27.50 % | 22.50 % | 27.50 % | 22.50 % | 100.00 % |
|  | % of total | 27.50 % | 22.50 % | 27.50 % | 22.50 % | 100.00 % |

Shaded areas highlight the cells where true and reported stimulation conditions overlap.
All verum stimulation conditions were correctly identified in 50% of cases, the sham conditions in 40% of cases. The distributions of true and perceived stimulation conditions are different with BF<sub>10</sub>=3979.

**Table A1.4.** Contingency table of true stimulation conditions vs. the stimulation condition participants believed to be in on visit 4.

|  |  | Participants’ reported stimulation condition visit 4 |  |  |  |  |
| True stimulation condition visit 4 |  | **Below DT** | **Above DT** | **At DT** | **Sham** | Total |
|---|---|---|---|---|---|---|
| **Below DT** | Count | 4.00 | 1.00 | 2.00 | 3.00 | 0.00 |
|  | % within row | 40.00 % | 10.00 % | 20.00 % | 30.00 % | 0.00 % |
|  | % of total | 10.00 % | 2.50 % | 5.00 % | 7.50 % | 0.00 % |
| **Above DT** | Count | 1.00 | 4.00 | 2.00 | 2.00 | 1.00 |
|  | % within row | 10.00 % | 40.00 % | 20.00 % | 20.00 % | 10.00 % |
|  | % of total | 2.50 % | 10.00 % | 5.00 % | 5.00 % | 2.50 % |
| **At DT** | Count | 4.00 | 2.00 | 2.00 | 2.00 | 0.00 |
|  | % within row | 40.00 % | 20.00 % | 20.00 % | 20.00 % | 0.00 % |
|  | % of total | 10.00 % | 5.00 % | 5.00 % | 5.00 % | 0.00 % |
| **Sham** | Count | 5.00 | 2.00 | 1.00 | 2.00 | 0.00 |
|  | % within row | 50.00 % | 20.00 % | 10.00 % | 20.00 % | 0.00 % |
|  | % of total | 12.50 % | 5.00 % | 2.50 % | 5.00 % | 0.00 % |
| **Total** | Count | 14.00 | 9.00 | 7.00 | 9.00 | 1.00 |
|  | % within row | 35.00 % | 22.50 % | 17.50 % | 22.50 % | 2.50 % |
|  | % of total | 35.00 % | 22.50 % | 17.50 % | 22.50 % | 2.50 % |

Shaded areas highlight the cells where true and reported stimulation conditions overlap.
Below and above stimulation conditions were correctly identified in 40% of cases, all other conditions in 20% of cases. The distributions of true and perceived stimulation conditions are different with BF<sub>10</sub>=10.39.

**Figure A2.**
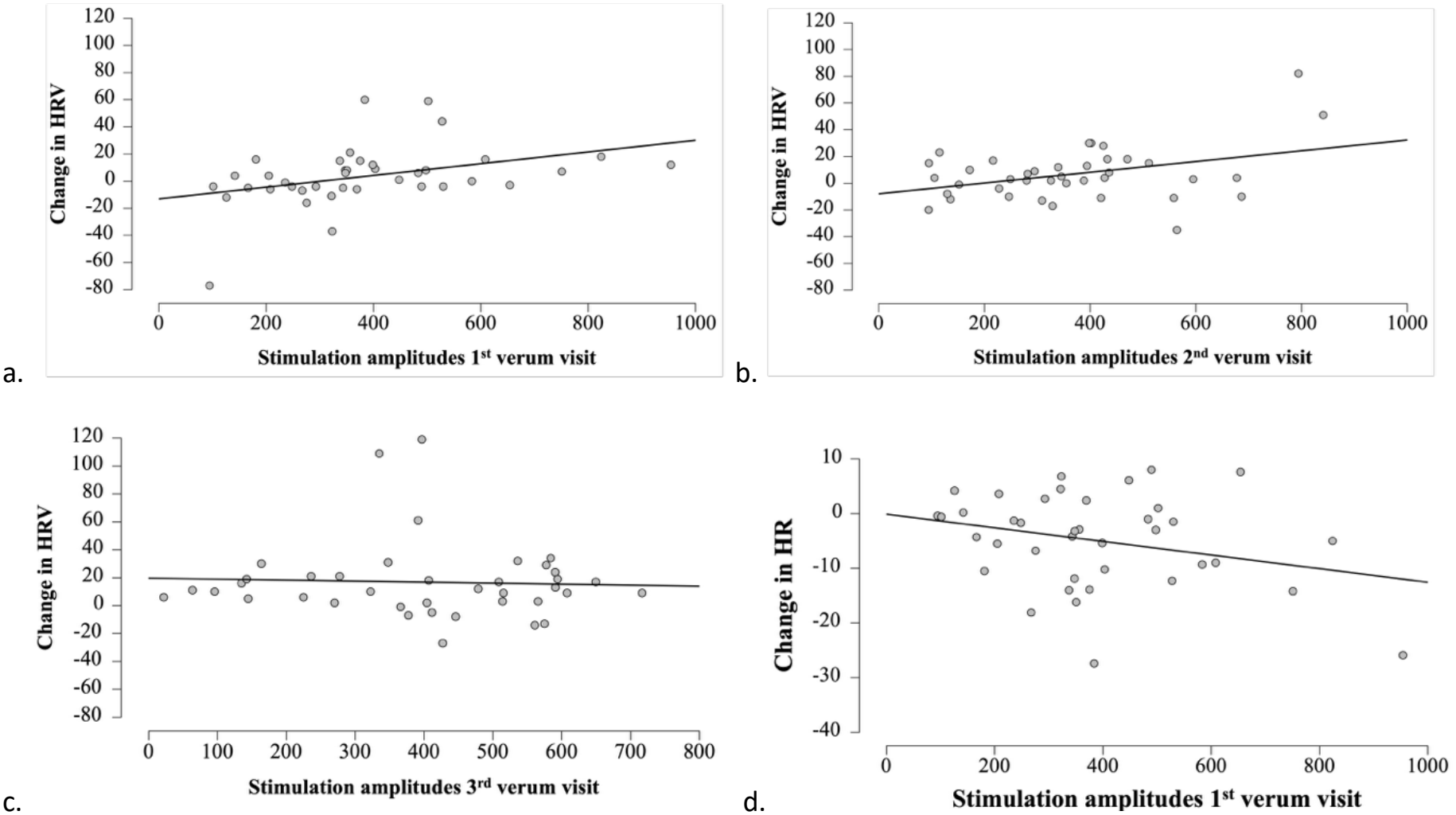
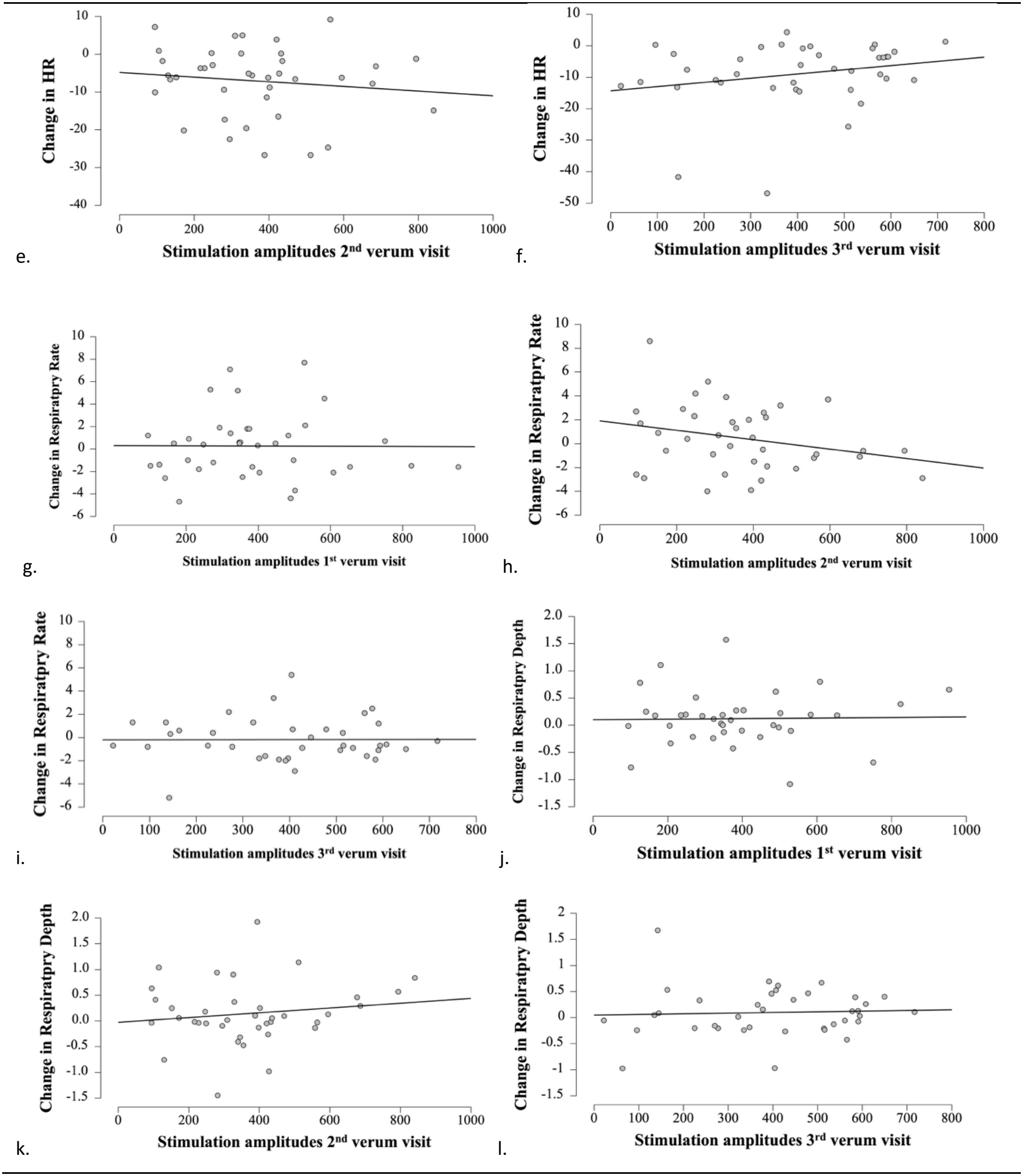
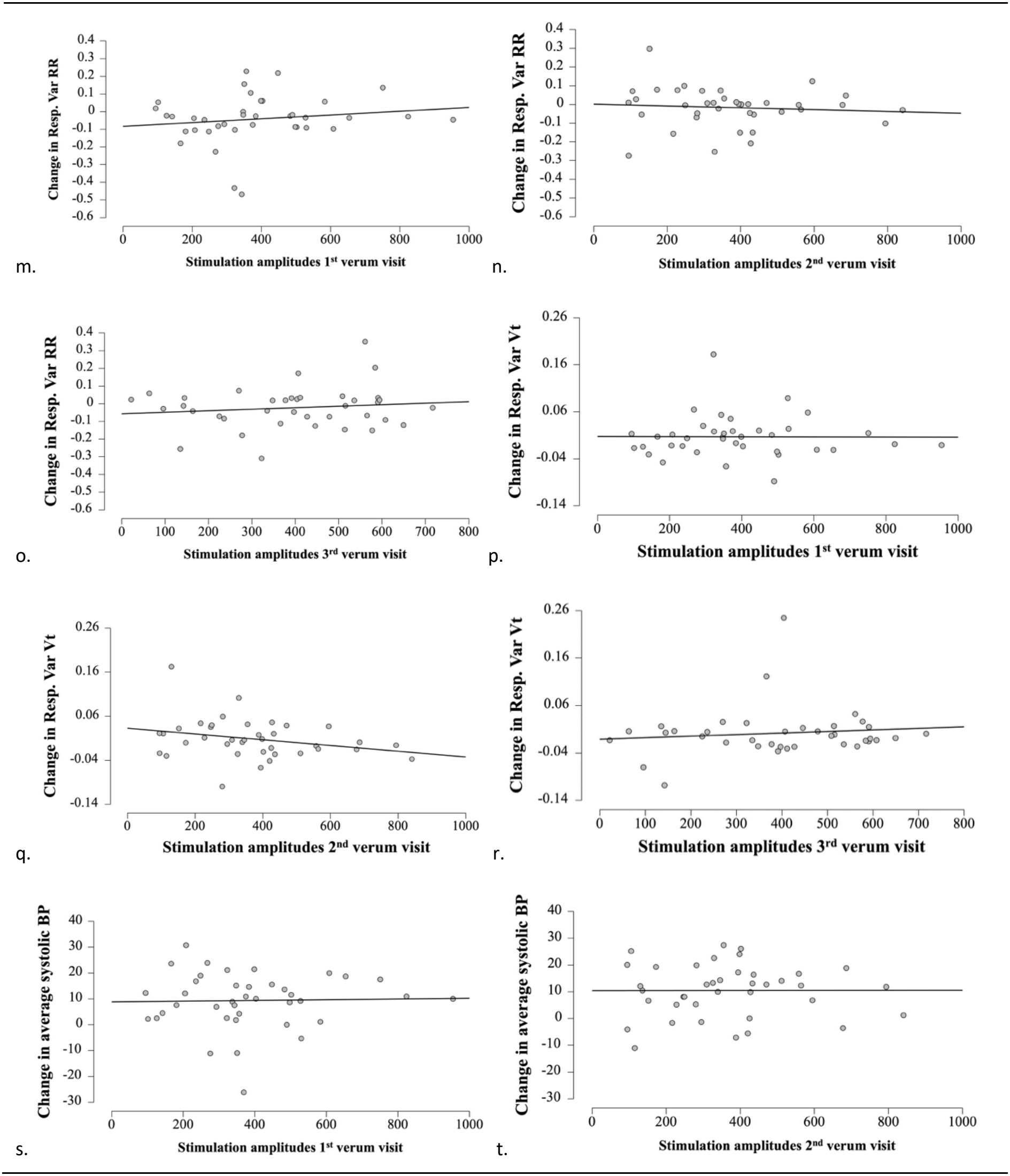
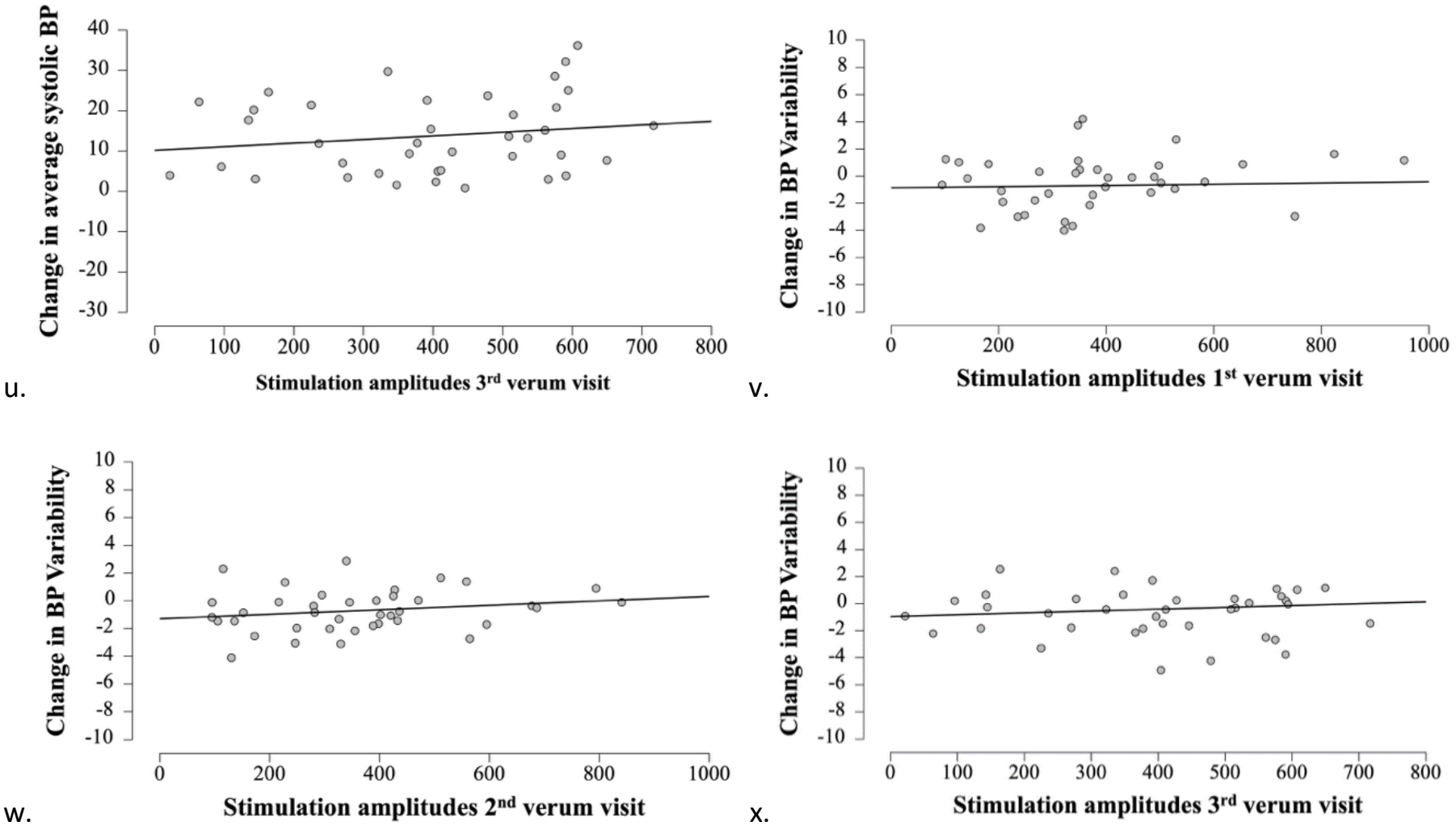
Scatterplots of the individual changes in physiological outcome measures and stimulation amplitudes for the three verum visits. The line corresponds to the regression line. Change was determined by subtracting physiological outcome indices in physio1 (baseline) from physio4 (after stimulation). **a., b., c.** Heart Rate Variability was assessed using the root mean square of successive differences (RMSSD) of the ECG R-peaks. **d., e., f.** Heart Rate was assessed as number of R-peaks per minute. **g., h., i.** Respiratory Rate was assessed by detecting respiratory peaks (after inhalation) and counting the number of these peaks per minute. **j., k., l.** Respiratory Depth was assessed by identifying the respiratory peaks (maxima) and then deducting the minimum in the respiratory signal after each peak thus rendering us with a measure of the difference in respiratory belt stretch between each inspiration (peaks) and expiration (minima). **m., n., o.** Correlated Variability of the Respiratory Rate is represented by the autocorrelation of the respiratory peaks. **p., q., r.** Correlated Variability of Ventilation is represented by the autocorrelation of the respiratory depths as computed in d. **s., t., u.** Average systolic blood pressure is the average over all systolic blood pressure peaks. **v., w., x.** Blood pressure variability is assessed using the coefficient of variation and defined as the standard deviation divided by the mean times 100.

**Table A2.** Effect of stimulation amplitudes on physiological measures Model Comparisons using Bayesian linear regressions.

| **Effect of stimulation amplitudes in first verum stimulation on HRV (RMSSD)** |  |  |  |  |  |
| Models | P(M) | P(M\|data) | Posterior Model Odds | BF<sub>10</sub> | R<sup>2</sup> |
|---|---|---|---|---|---|
| **M0**: Null Model (incl. physio 1, age, gender) | 0.500 | 0.423 | 0.733 | 1.000 | 0.539 |
| **M1**: Stimulation Amplitude Model | 0.500 | 0.577 | 1.364 | 1.364 | 0.584 |
| **Effect of stimulation amplitudes in second verum stimulation on HRV (RMSSD)** |  |  |  |  |  |
| Models | P(M) | P(M\|data) | Posterior Model Odds | BF<sub>10</sub> | R<sup>2</sup> |
| **M0**: Null Model (incl. physio 1, age, gender) | 0.500 | 0.240 | 0.317 | 1.000 | 0.618 |
| **M1**: Stimulation Amplitude Model | 0.500 | 0.760 | 3.159 | 3.159 | 0.676 |
| **Effect of stimulation amplitudes in third verum stimulation on HRV (RMSSD)** |  |  |  |  |  |
| Models | P(M) | P(M\|data) | Posterior Model Odds | BF<sub>10</sub> | R<sup>2</sup> |
| **M0**: Null Model (incl. physio 1, age, gender) | 0.500 | 0.690 | 2.231 | 1.000 | 0.240 |
| **M1**: Stimulation Amplitude Model | 0.500 | 0.310 | 0.448 | 0.448 | 0.240 |
| **Effect of stimulation amplitudes in first verum stimulation on HR** |  |  |  |  |  |
| Models | P(M) | P(M\|data) | Posterior Model Odds | BF<sub>10</sub> | R<sup>2</sup> |
| **M0**: Null Model (incl. physio 1, age, gender) | 0.500 | 0.841 | 5.283 | 1.000 | 0.747 |
| **M1**: Stimulation Amplitude Model | 0.500 | 0.159 | 0.189 | 0.189 | 0.747 |
| **Effect of stimulation amplitudes in second verum stimulation on HR** |  |  |  |  |  |
| Models | P(M) | P(M\|data) | Posterior Model Odds | BF<sub>10</sub> | R<sup>2</sup> |
| **M0**: Null Model (incl. physio 1, age, gender) | 0.500 | 0.771 | 3.374 | 1.000 | 0.825 |
| **M1**: Stimulation Amplitude Model | 0.500 | 0.229 | 0.296 | 0.296 | 0.832 |
| **Effect of stimulation amplitudes in third verum stimulation on HR** |  |  |  |  |  |
| Models | P(M) | P(M\|data) | Posterior Model Odds | BF<sub>10</sub> | R<sup>2</sup> |
| **M0**: Null Model (incl. physio 1, age, gender) | 0.500 | 0.633 | 1.725 | 1.000 | 0.673 |
| **M1**: Stimulation Amplitude Model | 0.500 | 0.367 | 0.580 | 0.580 | 0.692 |
| **Effect of stimulation amplitudes in first verum stimulation on Respiratory Rate** |  |  |  |  |  |
| Models | P(M) | P(M\|data) | Posterior Model Odds | BF<sub>10</sub> | R<sup>2</sup> |
| **M0**: Null Model (incl. physio 1, age, gender) | 0.500 | 0.742 | 2.871 | 1.000 | 0.439 |
| **M1**: Stimulation Amplitude Model | 0.500 | 0.258 | 0.348 | 0.348 | 0.439 |
| **Effect of stimulation amplitudes in second verum stimulation on Respiratory Rate** |  |  |  |  |  |
| Models | P(M) | P(M\|data) | Posterior Model Odds | BF<sub>10</sub> | R<sup>2</sup> |
| **M0**: Null Model (incl. physio 1, age, gender) | 0.500 | 0.630 | 1.706 | 1.000 | 0.419 |
| **M1**: Stimulation Amplitude Model | 0.500 | 0.370 | 0.586 | 0.586 | 0.440 |
| **Effect of stimulation amplitudes in third verum stimulation on Respiratory Rate** |  |  |  |  |  |
| Models | P(M) | P(M\|data) | Posterior Model Odds | BF<sub>10</sub> | R<sup>2</sup> |
| **M0**: Null Model (incl. physio 1, age, gender) | 0.500 | 0.826 | 4.763 | 1.000 | 0.733 |
| **M1**: Stimulation Amplitude Model | 0.500 | 0.174 | 0.210 | 0.210 | 0.734 |
| **Effect of stimulation amplitudes in first verum stimulation on Respiratory Depth** |  |  |  |  |  |
| Models | P(M) | P(M\|data) | Posterior Model Odds | BF<sub>10</sub> | R<sup>2</sup> |
| **M0**: Null Model (incl. physio 1, age, gender) | 0.500 | 0.717 | 2.537 | 1.000 | 0.365 |
| **M1**: Stimulation Amplitude Model | 0.500 | 0.283 | 0.394 | 0.394 | 0.366 |
| **Effect of stimulation amplitudes in second verum stimulation on Respiratory Depth** |  |  |  |  |  |
| Models | P(M) | P(M\|data) | Posterior Model Odds | BF<sub>10</sub> | R<sup>2</sup> |
| **M0**: Null Model (incl. physio 1, age, gender) | 0.500 | 0.677 | 2.097 | 1.000 | 0.325 |
| **M1**: Stimulation Amplitude Model | 0.500 | 0.323 | 0.477 | 0.477 | 0.333 |
| **Effect of stimulation amplitudes in third verum stimulation on Respiratory Depth** |  |  |  |  |  |
| Models | P(M) | P(M\|data) | Posterior Model Odds | BF<sub>10</sub> | R<sup>2</sup> |
| **M0**: Null Model (incl. physio 1, age, gender) | 0.500 | 0.796 | 3.909 | 1.000 | 0.620 |
| **M1**: Stimulation Amplitude Model | 0.500 | 0.204 | 0.256 | 0.256 | 0.620 |
| **Effect of stimulation amplitudes in first verum stimulation on Respiratory Variability of RR** |  |  |  |  |  |
| Models | P(M) | P(M\|data) | Posterior Model Odds | BF<sub>10</sub> | R<sup>2</sup> |
| **M0**: Null Model (incl. physio 1, age, gender) | 0.500 | 0.654 | 1.888 | 1.000 | 0.134 |
| **M1**: Stimulation Amplitude Model | 0.500 | 0.346 | 0.530 | 0.530 | 0.137 |
| **Effect of stimulation amplitudes in second verum stimulation on Respiratory Variability of RR** |  |  |  |  |  |
| Models | P(M) | P(M\|data) | Posterior Model Odds | BF<sub>10</sub> | R<sup>2</sup> |
| **M0**: Null Model (incl. physio 1, age, gender) | 0.500 | 0.527 | 1.113 | 1.000 | 0.106 |
| **M1**: Stimulation Amplitude Model | 0.500 | 0.473 | 0.899 | 0.899 | 0.145 |
| **Effect of stimulation amplitudes in third verum stimulation on Respiratory Variability of RR** |  |  |  |  |  |
| Models | P(M) | P(M\|data) | Posterior Model Odds | BF<sub>10</sub> | R<sup>2</sup> |
| **M0**: Null Model (incl. physio 1, age, gender) | 0.500 | 0.637 | 1.757 | 1.000 | 0.126 |
| **M1**: Stimulation Amplitude Model | 0.500 | 0.363 | 0.569 | 0.569 | 0.134 |
| **Effect of stimulation amplitudes in first verum stimulation on Respiratory Variability of Vt** |  |  |  |  |  |
| Models | P(M) | P(M\|data) | Posterior Model Odds | BF<sub>10</sub> | R<sup>2</sup> |
| **M0**: Null Model (incl. physio 1, age, gender) | 0.500 | 0.775 | 3.444 | 1.000 | 0.549 |
| **M1**: Stimulation Amplitude Model | 0.500 | 0.225 | 0.290 | 0.290 | 0.549 |
| **Effect of stimulation amplitudes in second verum stimulation on Respiratory Variability of Vt** |  |  |  |  |  |
| Models | P(M) | P(M\|data) | Posterior Model Odds | BF<sub>10</sub> | R<sup>2</sup> |
| **M0**: Null Model (incl. physio 1, age, gender) | 0.500 | 0.647 | 1.830 | 1.000 | 0.403 |
| **M1**: Stimulation Amplitude Model | 0.500 | 0.353 | 0.547 | 0.547 | 0.420 |
| **Effect of stimulation amplitudes in third verum stimulation on Respiratory Variability of Vt** |  |  |  |  |  |
| Models | P(M) | P(M\|data) | Posterior Model Odds | BF<sub>10</sub> | R<sup>2</sup> |
| **M0**: Null Model (incl. physio 1, age, gender) | 0.500 | 0.765 | 3.255 | 1.000 | 0.643 |
| **M1**: Stimulation Amplitude Model | 0.500 | 0.235 | 0.307 | 0.307 | 0.649 |
| **Effect of stimulation amplitudes in first verum stimulation on average Systolic Blood Pressure** |  |  |  |  |  |
| Models | P(M) | P(M\|data) | Posterior Model Odds | BF<sub>10</sub> | R<sup>2</sup> |
| **M0**: Null Model (incl. physio 1, age, gender) | 0.500 | 0.789 | 3.737 | 1.000 | 0.594 |
| **M1**: Stimulation Amplitude Model | 0.500 | 0.211 | 0.268 | 0.268 | 0.549 |
| **Effect of stimulation amplitudes in second verum stimulation on average Systolic Blood Pressure** |  |  |  |  |  |
| Models | P(M) | P(M\|data) | Posterior Model Odds | BF<sub>10</sub> | R<sup>2</sup> |
| **M0**: Null Model (incl. physio 1, age, gender) | 0.500 | 0.766 | 3.281 | 1.000 | 0.588 |
| **M1**: Stimulation Amplitude Model | 0.500 | 0.234 | 0.305 | 0.305 | 0.591 |
| **Effect of stimulation amplitudes in third verum stimulation on average Systolic Blood Pressure** |  |  |  |  |  |
| Models | P(M) | P(M\|data) | Posterior Model Odds | BF<sub>10</sub> | R<sup>2</sup> |
| **M0**: Null Model (incl. physio 1, age, gender) | 0.500 | 0.736 | 2.795 | 1.000 | 0.624 |
| **M1**: Stimulation Amplitude Model | 0.500 | 0.264 | 0.358 | 0.358 | 0.633 |
| **Effect of stimulation amplitudes in first verum stimulation on Blood Pressure Variability** |  |  |  |  |  |
| Models | P(M) | P(M\|data) | Posterior Model Odds | BF<sub>10</sub> | R<sup>2</sup> |
| **M0**: Null Model (incl. physio 1, age, gender) | 0.500 | 0.658 | 1.927 | 1.000 | 0.234 |
| **M1**: Stimulation Amplitude Model | 0.500 | 0.342 | 0.519 | 0.519 | 0.242 |
| **Effect of stimulation amplitudes in second verum stimulation on Blood Pressure Variability** |  |  |  |  |  |
| Models | P(M) | P(M\|data) | Posterior Model Odds | BF<sub>10</sub> | R<sup>2</sup> |
| **M0**: Null Model (incl. physio 1, age, gender) | 0.500 | 0.605 | 1.534 | 1.000 | 0.294 |
| **M1**: Stimulation Amplitude Model | 0.500 | 0.395 | 0.652 | 0.652 | 0.317 |
| **Effect of stimulation amplitudes in third verum stimulation on Blood Pressure Variability** |  |  |  |  |  |
| Models | P(M) | P(M\|data) | Posterior Model Odds | BF<sub>10</sub> | R<sup>2</sup> |
| **M0**: Null Model (incl. physio 1, age, gender) | 0.500 | 0.666 | 1.991 | 1.000 | 0.139 |
| **M1**: Stimulation Amplitude Model | 0.500 | 0.334 | 0.502 | 0.502 | 0.139 |

**Figure A3.**
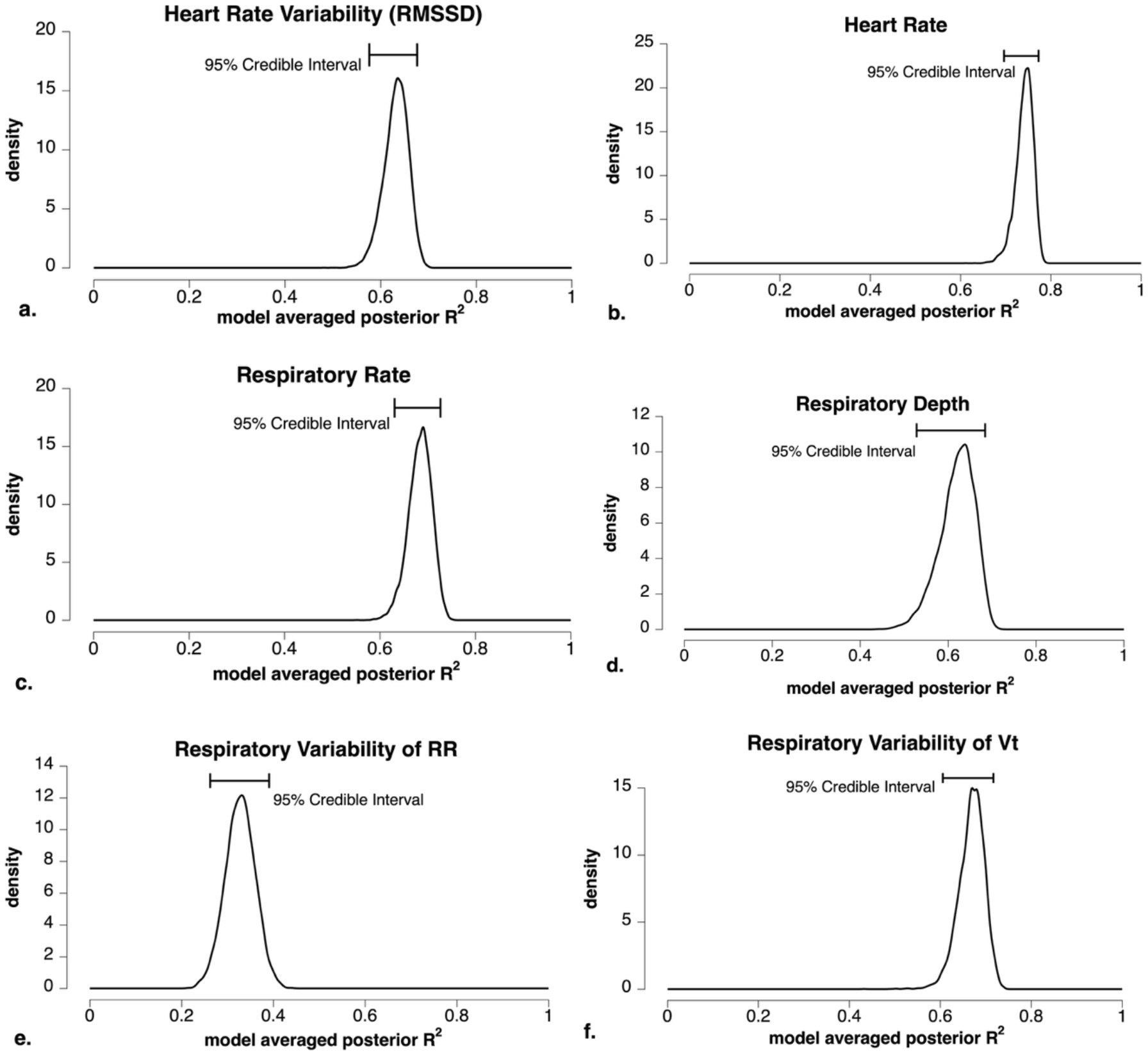
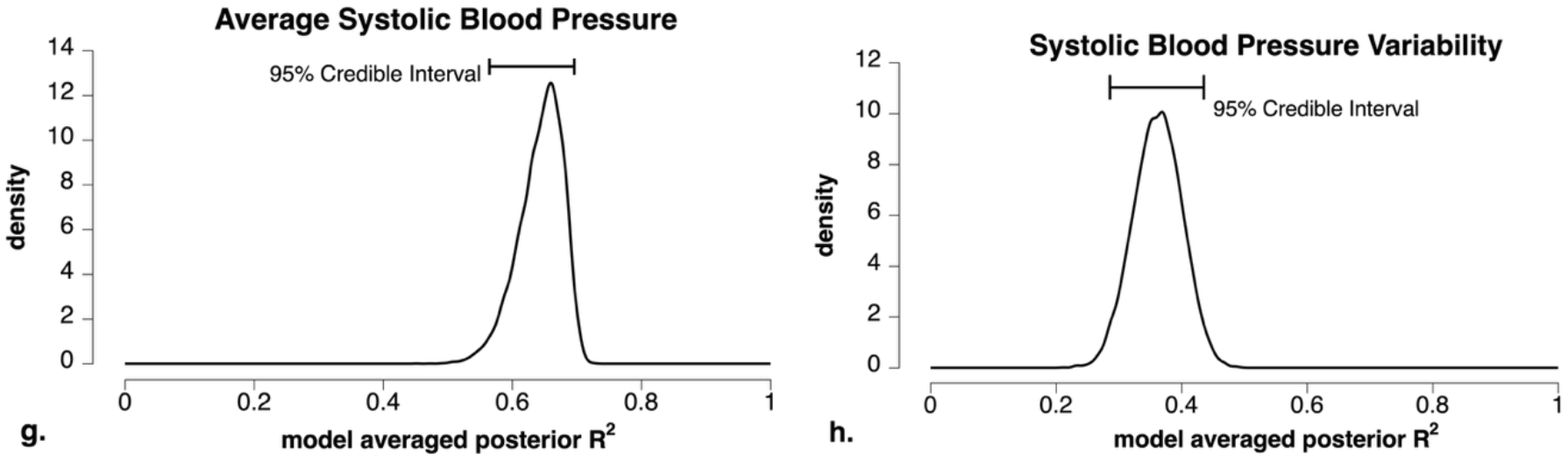
Posterior Densities of model averaged R^2^ for all models tested for Hypothesis 6.

## ACKNOWLEDGMENTS

We would like to thank Raquel Videira, Joelle Pais Sava, Sebastian Grässli, and Natalie Araya Araya for supporting the execution of the study and Klaas Enno Stephan for his valuable inputs. FHP was supported by the *Brainstorm Program* at the Robert J. & Nancy D. Carney Institute for Brain Science

## DISCLAIMERS

Na.

## AUTHOR CONTRIBUTIONS

Identify which authors participated in the research: KVW, SI, FP, MT, EK, and KS conceived and designed the study. KVW, LK, NZ, MB, NF, MH, SM, LK, and SI performed the experiments and were responsible for documentation, KVW analyzed data, interpreted results of experiments, prepared figures, and drafted the manuscript. SI reviewed the analysis and task code. All the listed authors edited and revised the manuscript and approved the final version of manuscript.

## REFERENCES

Aaronson, S. T., Carpenter, L. L., Conway, C. R., Reimherr, F. W., Lisanby, S. H., Schwartz, T. L., Moreno, F. A., Dunner, D. L., Lesem, M. D., Thompson, P. M., Husain, M., Vine, C. J., Banov, M. D., Bernstein, L. P., Lehman, R. B., Brannon, G. E., Keepers, G. A., O’Reardon, J. P., Rudolph, R. L., & Bunker, M. (2013). Vagus Nerve Stimulation Therapy Randomized to Different Amounts of Electrical Charge for Treatment-Resistant Depression: Acute and Chronic Effects. Brain Stimulation, 6(4), 631–640. 10.1016/j.brs.2012.09.013

Al, E., Iliopoulos, F., Nikulin, V. V., & Villringer, A. (2021). Heartbeat and somatosensory perception. NeuroImage, 238, 118247. 10.1016/j.neuroimage.2021.118247

Alicart, H., Heldmann, M., Göttlich, M., Obst, M. A., Tittgemeyer, M., & Münte, T. F. (2021). Modulation of visual processing of food by transcutaneous vagus nerve stimulation (tVNS). Brain Imaging and Behavior, 15(4), 1886–1897. 10.1007/s11682-020-00382-8

Ambrosini, E., Finotti, G., Azevedo, R. T., Tsakiris, M., & Ferri, F. (2019). Seeing myself through my heart: Cortical processing of a single heartbeat speeds up self-face recognition. Biological Psychology, 144, 64–73. 10.1016/j.biopsycho.2019.03.006

Awal, A., Mostafa, S. S., & Ahmad, M. (2011). Performance analysis of Savitzky-Golay smoothing filter using ECG signal. International Journal of Computer and Information Technology, 01(02), 90–95.

Badran, B. W., Mithoefer, O. J., Summer, C. E., LaBate, N. T., Glusman, C. E., Badran, A. W., DeVries, W. H., Summers, P. M., Austelle, C. W., McTeague, L. M., Borckardt, J. J., & George, M. S. (2018). Short trains of transcutaneous auricular vagus nerve stimulation (taVNS) have parameter-specific effects on heart rate. Brain Stimulation, 11(4), 699–708. 10.1016/j.brs.2018.04.004

Berger, L., Likar, R., Perruchoud, C., Kampusch, S., Le, V. H., Zeiner, K., Stremnitzer, C., Moscato, F., & Haberbusch, M. (2026). Sustained blood pressure reduction associated with percutaneous auricular vagus nerve stimulation in hypertensive chronic pain patients: A retrospective dual-center analysis. Frontiers in Cardiovascular Medicine, 13. 10.3389/fcvm.2026.1736774

Berthoud, H.-R., & Neuhuber, W. L. (2000a). Functional and chemical anatomy of the afferent vagal system. Autonomic Neuroscience, Fever:The Role of the Vagus Nerve, 85(1), 1–17. 10.1016/S1566-0702(00)00215-0

Berthoud, H.-R., & Neuhuber, W. L. (2000b). Functional and chemical anatomy of the afferent vagal system. Autonomic Neuroscience, 85(1–3), 1–17. 10.1016/S1566-0702(00)00215-0

Borges, U., Laborde, S., & Raab, M. (2019a). Influence of transcutaneous vagus nerve stimulation on cardiac vagal activity: Not different from sham stimulation and no effect of stimulation intensity. PLOS ONE, 14(10), e0223848. 10.1371/journal.pone.0223848

Borges, U., Laborde, S., & Raab, M. (2019b). Influence of transcutaneous vagus nerve stimulation on cardiac vagal activity: Not different from sham stimulation and no effect of stimulation intensity. PLOS ONE, 14(10), e0223848. 10.1371/journal.pone.0223848

Borges, U., Pfannenstiel, M., Tsukahara, J., Laborde, S., Klatt, S., & Raab, M. (2021). Transcutaneous vagus nerve stimulation via tragus or cymba conchae: Are its psychophysiological effects dependent on the stimulation area? International Journal of Psychophysiology, 161, 64–75. 10.1016/j.ijpsycho.2021.01.003

Borgmann, D., Rigoux, L., Kuzmanovic, B., Edwin Thanarajah, S., Münte, T. F., Fenselau, H., & Tittgemeyer, M. (2021). Technical Note: Modulation of fMRI brainstem responses by transcutaneous vagus nerve stimulation. NeuroImage, 244, 118566. 10.1016/j.neuroimage.2021.118566

Brener, J., & Ring, C. (2016). Towards a psychophysics of interoceptive processes: The measurement of heartbeat detection. Philosophical Transactions of the Royal Society B: Biological Sciences, 371(1708), 20160015. 10.1098/rstb.2016.0015

Burger, A. M., D’Agostini, M., Verkuil, B., & Van Diest, I. (2020). Moving beyond belief: A narrative review of potential biomarkers for transcutaneous vagus nerve stimulation. Psychophysiology, 57(6), e13571. 10.1111/psyp.13571

Burger, A. M., Verkuil, B., Van Diest, I., Van der Does, W., Thayer, J. F., & Brosschot, J. F. (2016). The effects of transcutaneous vagus nerve stimulation on conditioned fear extinction in humans. Neurobiology of Learning and Memory, 132, 49–56. 10.1016/j.nlm.2016.05.007

Butt, M. F., Albusoda, A., Farmer, A. D., & Aziz, Q. (2020a). The anatomical basis for transcutaneous auricular vagus nerve stimulation. Journal of Anatomy, 236(4), 588–611. 10.1111/joa.13122

Butt, M. F., Albusoda, A., Farmer, A. D., & Aziz, Q. (2020b). The anatomical basis for transcutaneous auricular vagus nerve stimulation. Journal of Anatomy, 236(4), 588–611. 10.1111/joa.13122

Camargo, L., Gianlorenço, A. C., Pacheco-Barrios, K., Pichardo, E., Costa, V., Choi, H., Song, J.-J., & Fregni, F. (2025). The effects of non-invasive transcutaneous auricular vagus nerve stimulation on resting-state delta oscillation: A randomized, double-blinded, sham-control trial. Scientific Reports, 15(1), 34531. 10.1038/s41598-025-17821-5

Charlton, P. H., Birrenkott, D. A., Bonnici, T., Pimentel, M. A. F., Johnson, A. E. W., Alastruey, J., Tarassenko, L., Watkinson, P. J., Beale, R., & Clifton, D. A. (2018). Breathing Rate Estimation From the Electrocardiogram and Photoplethysmogram: A Review. IEEE Reviews in Biomedical Engineering, 11, 2–20. 10.1109/RBME.2017.2763681

Ciccone, A. B., Siedlik, J. A., Wecht, J. M., Deckert, J. A., Nguyen, N. D., & Weir, J. P. (2017). Reminder: RMSSD and SD1 are identical heart rate variability metrics. Muscle & Nerve, 56(4), 674–678. 10.1002/mus.25573

Cimpianu, C.-L., Strube, W., Falkai, P., Palm, U., & Hasan, A. (2017). Vagus nerve stimulation in psychiatry: A systematic review of the available evidence. Journal of Neural Transmission, 124(1), 145–158. 10.1007/s00702-016-1642-2

Critchley, H. D., & Garfinkel, S. N. (2017). Interoception and emotion. Current Opinion in Psychology, Emotion, 17, 7–14. 10.1016/j.copsyc.2017.04.020

Cutsforth-Gregory, J., & Bennaroch, E. E. (2017). Nucleus of the solitary tract, medullary reflexes, and clinical implications. Neurology, 88(12). https://n.neurology.org/content/88/12/1187.short

Davidson, N. S., Goldner, S., & McCloskey, D. I. (1976). Respiratory modulation of barareceptor and chemoreceptor reflexes affecting heart rate and cardiac vagal efferent nerve activity. The Journal of Physiology, 259(2), 523–530. 10.1113/jphysiol.1976.sp011480

De Couck, M., Cserjesi, R., Caers, R., Zijlstra, W. P., Widjaja, D., Wolf, N., Luminet, O., Ellrich, J., & Gidron, Y. (2017). Effects of short and prolonged transcutaneous vagus nerve stimulation on heart rate variability in healthy subjects. Autonomic Neuroscience, 203, 88–96. 10.1016/j.autneu.2016.11.003

de Souza, J. G. V., de Souza, D. P., da Silva, C. A. A., Martins Sá, R. W., Paton, J. F. R., da Silva, M. P., & Moraes, D. J. A. (2024). Electrophysiological Properties and Morphology of Cardiac and Pulmonary Motoneurons within the Dorsal Motor Nucleus of the Vagus of Rats. Neuroscience, 551, 153–165. 10.1016/j.neuroscience.2024.05.038

Deng, H., Xiao, X., Yang, T., Ritola, K., Hantman, A., Li, Y., Huang, Z. J., & Li, B. (2021). A genetically defined insula-brainstem circuit selectively controls motivational vigor. Cell, 184(26), 6344–6360.e18. 10.1016/j.cell.2021.11.019

Dietrich, S., Smith, J., Scherzinger, C., Hofmann-Preiß, K., Freitag, T., Eisenkolb, A., & Ringler, R. (2008). A novel transcutaneous vagus nerve stimulation leads to brainstem and cerebral activations measured by functional MRI / Funktionelle Magnetresonanztomographie zeigt Aktivierungen des Hirnstamms und weiterer zerebraler Strukturen unter transkutaner Vagusnervstimulation. Biomedizinische Technik/Biomedical Engineering, 53(3), 104–111. 10.1515/BMT.2008.022

Dunn, B. D., Stefanovitch, I., Evans, D., Oliver, C., Hawkins, A., & Dalgleish, T. (2010). Can you feel the beat? Interoceptive awareness is an interactive function of anxiety- and depression-specific symptom dimensions. Behaviour Research and Therapy, 48(11), 1133–1138. 10.1016/j.brat.2010.07.006

Dyck, Z. van, Vögele, C., Blechert, J., Lutz, A. P. C., Schulz, A., & Herbert, B. M. (2016). The Water Load Test As a Measure of Gastric Interoception: Development of a Two-Stage Protocol and Application to a Healthy Female Population. PLOS ONE, 11(9), e0163574. 10.1371/journal.pone.0163574

Ellrich, J. (2011). Transcutaneous Vagus Nerve Stimulation. European Neurological Review, 6(4), 254. 10.17925/ENR.2011.06.04.254

Erman, A. B. K., Alexandra E; Hogikyan, Norman D; Feldman, Eva L. (2009). Disorders of Cranial Nerves IX and X. Seminars in Neurology, 29(01), 085–092. 10.1055/s-0028-1124027

Fallgatter, A. J., Neuhauser, B., Herrmann, M. J., Ehlis, A.-C., Wagener, A., Scheuerpflug, P., Reiners, K., & Riederer, P. (2003). Far field potentials from the brain stem after transcutaneous vagus nerve stimulation. Journal of Neural Transmission, 110(12), 1437–1443. 10.1007/s00702-003-0087-6

Farmer, A. D., Strzelczyk, A., Finisguerra, A., Gourine, A. V., Gharabaghi, A., Hasan, A., Burger, A. M., Jaramillo, A. M., Mertens, A., Majid, A., Verkuil, B., Badran, B. W., Ventura-Bort, C., Gaul, C., Beste, C., Warren, C. M., Quintana, D. S., Hämmerer, D., Freri, E., … Koenig, J. (2021). International Consensus Based Review and Recommendations for Minimum Reporting Standards in Research on Transcutaneous Vagus Nerve Stimulation (Version 2020). Frontiers in Human Neuroscience, 14. 10.3389/fnhum.2020.568051

Frangos, E., Ellrich, J., & Komisaruk, B. R. (2015). Non-invasive Access to the Vagus Nerve Central Projections via Electrical Stimulation of the External Ear: fMRI Evidence in Humans. Brain Stimulation, 8(3), 624–636. 10.1016/j.brs.2014.11.018

Garcia, R. G., Staley, R., Aroner, S., Stowell, J., Sclocco, R., Napadow, V., Barbieri, R., & Goldstein, J. M. (2022). Optimization of respiratory-gated auricular vagus afferent nerve stimulation for the modulation of blood pressure in hypertension. Frontiers in Neuroscience, 16. 10.3389/fnins.2022.1038339

García-Pérez, M. A. (2001). Yes-No Staircases with Fixed Step Sizes: Psychometric Properties and Optimal Setup: Optometry and Vision Science, 78(1), 56–64. 10.1097/00006324-200101010-00015

García-Pérez, M. A. (1998). Forced-choice staircases with fixed step sizes: Asymptotic and small-sample properties. Vision Research, 38(12), 1861–1881. 10.1016/S0042-6989(97)00340-4

Garfinkel, S. N., & Critchley, H. D. (2016). Threat and the Body: How the Heart Supports Fear Processing. Trends in Cognitive Sciences, 20(1), 34–46. 10.1016/j.tics.2015.10.005

Garfinkel, S. N., Manassei, M. F., Hamilton-Fletcher, G., In den Bosch, Y., Critchley, H. D., & Engels, M. (2016). Interoceptive dimensions across cardiac and respiratory axes. Philosophical Transactions of the Royal Society B: Biological Sciences, 371(1708), 20160014. 10.1098/rstb.2016.0014

Garfinkel, S. N., Schulz, A., & Tsakiris, M. (2022). Addressing the need for new interoceptive methods. Biological Psychology, 170, 108322. 10.1016/j.biopsycho.2022.108322

Goggins, E., Mitani, S., & Tanaka, S. (2022). Clinical perspectives on vagus nerve stimulation: Present and future. Clinical Science, 136(9), 695–709. 10.1042/CS20210507

González, H. F. J., Yengo-Kahn, A., & Englot, D. J. (2019). Vagus Nerve Stimulation for the Treatment of Epilepsy. Neurosurgery Clinics of North America, 30(2), 219–230. 10.1016/j.nec.2018.12.005

Gray, M. A., Harrison, N. A., Wiens, S., & Critchley, H. D. (2007). Modulation of emotional appraisal by false physiological feedback during fMRI. PloS One, 2(6), e546. 10.1371/journal.pone.0000546

Greenwood, B. M., & Garfinkel, S. N. (2025). Interoceptive Mechanisms and Emotional Processing. Annual Review of Psychology, 76(Volume 76, 2025), 59–86. 10.1146/annurev-psych-020924-125202

Grund, M., Al, E., Pabst, M., Dabbagh, A., Stephani, T., Nierhaus, T., Gaebler, M., & Villringer, A. (2022). Respiration, Heartbeat, and Conscious Tactile Perception. Journal of Neuroscience, 42(4), 643–656. 10.1523/JNEUROSCI.0592-21.2021

Han, W., Tellez, L. A., Perkins, M. H., Perez, I. O., Qu, T., Ferreira, J., Ferreira, T. L., Quinn, D., Liu, Z.-W., Gao, X.-B., Kaelberer, M. M., Bohórquez, D. V., Shammah-Lagnado, S. J., Lartigue, G. de, & Araujo, I. E. de. (2018). A Neural Circuit for Gut-Induced Reward. Cell, 175(3), 665–678.e23. 10.1016/j.cell.2018.08.049

Hargittai, S. (2005). Filters in ECG Signal Processing. 763–766.

Harrison, O. K., Garfinkel, S. N., Marlow, L., Finnegan, S. L., Marino, S., Köchli, L., Allen, M., Finnemann, J., Keur-Huizinga, L., Harrison, S. J., Stephan, K. E., Pattinson, K. T. S., & Fleming, S. M. (2021). The Filter Detection Task for measurement of breathing-related interoception and metacognition. Biological Psychology, 165, 108185. 10.1016/j.biopsycho.2021.108185

Harrison, O. K., Köchli, L., Marino, S., Luechinger, R., Hennel, F., Brand, K., Hess, A. J., Frässle, S., Iglesias, S., Vinckier, F., Petzschner, F. H., Harrison, S. J., & Stephan, K. E. (2021). Interoception of breathing and its relationship with anxiety. Neuron, 109(24), 4080–4093.e8. 10.1016/j.neuron.2021.09.045

Hernandez, M. F., & Chang, T. I. (2023). The Need to Reduce Variability in the Study of Blood Pressure Variability. American Journal of Kidney Diseases, 81(4), 379–381. 10.1053/j.ajkd.2022.10.008

Hodossy, L., Ainley, V., & Tsakiris, M. (2021). How do we relate to our heart? Neurobehavioral differences across three types of engagement with cardiac interoception. Biological Psychology, 165, 108198. 10.1016/j.biopsycho.2021.108198

Holt, M. K., Valderrama, N., Polanco, M. J., Hayter, I., Badenoch, E. G., Trapp, S., & Rinaman, L. (2025). Modulation of stress-related behaviour by preproglucagon neurons and hypothalamic projections to the nucleus of the solitary tract. Molecular Metabolism, 91, 102076. 10.1016/j.molmet.2024.102076

Hord, E. D., Evans, M. S., Mueed, S., Adamolekun, B., & Naritoku, D. K. (2003). The effect of vagus nerve stimulation on migraines. The Journal of Pain, 4(9), 530–534. 10.1016/j.jpain.2003.08.001

Huang, T. X., Wang, S., & Ran, C. (2025). Interoceptive processing in the nucleus of the solitary tract. Current Opinion in Neurobiology, 93, 103021. 10.1016/j.conb.2025.103021

Huerta, T. S., Chen, A. C., Chaudhry, S., Tynan, A., Morgan, T., Park, K., Adamovich-Zeitlin, R., Haider, B., Li, J. H., Nagpal, M., Zanos, S., Pavlov, V. A., Brines, M., Zanos, T. P., Chavan, S. S., Tracey, K. J., & Chang, E. H. (2025). Neural representation of cytokines by vagal sensory neurons. Nature Communications, 16(1), 3840. 10.1038/s41467-025-59248-6

JASP Team. (2026). JASP (Version 0.99.0)[Computer software] (Version 0.99.0) [Computer software].

Kaernbach, C. (1991). Simple adaptive testing with the weighted up-down method. Perception & Psychophysics, 49(3), 227–229. 10.3758/bf03214307

Kampusch, S., Kaniusas, E., & Széles, J. C. (2015). Modulation of Muscle Tone and Sympathovagal Balance in Cervical Dystonia Using Percutaneous Stimulation of the Auricular Vagus Nerve: Auricular Vagus Nerve Stimulation in Dystonia. Artificial Organs, 39(10), E202–E212. 10.1111/aor.12621

Kaniusas, E., Kampusch, S., Tittgemeyer, M., Panetsos, F., Gines, R. F., Papa, M., Kiss, A., Podesser, B., Cassara, A. M., Tanghe, E., Samoudi, A. M., Tarnaud, T., Joseph, W., Marozas, V., Lukosevicius, A., Ištuk, N., Lechner, S., Klonowski, W., Varoneckas, G., … Šarolić, A. (2019). Current Directions in the Auricular Vagus Nerve Stimulation II – An Engineering Perspective. Frontiers in Neuroscience, 13, 772. 10.3389/fnins.2019.00772

Kaniusas, E., Kampusch, S., Tittgemeyer, M., Panetsos, F., Gines, R. F., Papa, M., Kiss, A., Podesser, B., Cassara, A. M., Tanghe, E., Samoudi, A. M., Tarnaud, T., Joseph, W., Marozas, V., Lukosevicius, A., Ištuk, N., Šarolić, A., Lechner, S., Klonowski, W., … Széles, J. C. (2019). Current Directions in the Auricular Vagus Nerve Stimulation I – A Physiological Perspective. Frontiers in Neuroscience, 13, 854. 10.3389/fnins.2019.00854

Kaniusas, E., Samoudi, A. M., Kampusch, S., Bald, K., Tanghe, E., Martens, L., Joseph, W., & Széles, J. C. (2020). Stimulation Pattern Efficiency in Percutaneous Auricular Vagus Nerve Stimulation: Experimental Versus Numerical Data. IEEE Transactions on Biomedical Engineering, 67(7), 1921–1935. IEEE Transactions on Biomedical Engineering. 10.1109/TBME.2019.2950777

Katona, P., Poitras, J., Barnett, G., & Terry, B. (1970). Cardiac vagal efferent activity and heart period in the carotid sinus reflex. American Journal of Physiology-Legacy Content, 218(4), 1030–1037. 10.1152/ajplegacy.1970.218.4.1030

Khalsa, S. S., Adolphs, R., Cameron, O. G., Critchley, H. D., Davenport, P. W., Feinstein, J. S., Feusner, J. D., Garfinkel, S. N., Lane, R. D., Mehling, W. E., Meuret, A. E., Nemeroff, C. B., Oppenheimer, S., Petzschner, F. H., Pollatos, O., Rhudy, J. L., Schramm, L. P., Simmons, W. K., Stein, M. B., … Zucker, N. (2018). Interoception and Mental Health: A Roadmap. Biological Psychiatry: Cognitive Neuroscience and Neuroimaging, 3(6), 501–513. 10.1016/j.bpsc.2017.12.004

Khalsa, S. S., Rudrauf, D., Sandesara, C., Olshansky, B., & Tranel, D. (2009). Bolus isoproterenol infusions provide a reliable method for assessing interoceptive awareness. *International Journal of Psychophysiology*, Central and Peripheral Nervous System Interactions: From Mind to Brain to Body, 72(1), 34–45. 10.1016/j.ijpsycho.2008.08.010

Kingdom, F. A. A., & Prins, N. (2016). Chapter 5—Adaptive Methods∗. In F. A. A. Kingdom & N. Prins (Eds.), Psychophysics (Second Edition) (Second Edition, pp. 119–148). Academic Press. 10.1016/B978-0-12-407156-8.00005-0

Kinoshita, H., Saku, K., Mano, J., Mannoji, H., Kanaya, S., & Sunagawa, K. (2022). Very short-term beat-by-beat blood pressure variability in the supine position at rest correlates well with the nocturnal blood pressure variability assessed by ambulatory blood pressure monitoring. Hypertension Research, 45(6), Article 6. 10.1038/s41440-022-00911-6

Klein, A. S., Dolensek, N., Weiand, C., & Gogolla, N. (2021). Fear balance is maintained by bodily feedback to the insular cortex in mice. Science, 374(6570), 1010–1015. 10.1126/science.abj8817

Koch, C., Wilhelm, M., Salzmann, S., Rief, W., & Euteneuer, F. (2019). A meta-analysis of heart rate variability in major depression. Psychological Medicine, 49(12), 1948–1957. 10.1017/S0033291719001351

Koizumi, K., Terui, N., & Kollai, M. (1985). Effect of cardiac vagal and sympathetic nerve activity on heart rate in rhythmic fluctuations. Journal of the Autonomic Nervous System, 12(2), 251–259. 10.1016/0165-1838(85)90065-7

Kollarik, M., Ru, F., & Brozmanova, M. (2010). Vagal afferent nerves with the properties of nociceptors. *Autonomic Neuroscience*, Visceral Afferents, 153(1), 12–20. 10.1016/j.autneu.2009.08.001

Krieger, J.-P., & Skibicka, K. P. (2025a). From Physiology to Psychiatry: Key Role of Vagal Interoceptive Pathways in Emotional Control. Biological Psychiatry, 98(6), 466–475. 10.1016/j.biopsych.2025.04.012

Krieger, J.-P., & Skibicka, K. P. (2025b). From Physiology to Psychiatry: Key Role of Vagal Interoceptive Pathways in Emotional Control. *Biological Psychiatry*, Transdiagnostic Approaches in Biological Psychiatry, 98(6), 466–475. 10.1016/j.biopsych.2025.04.012

Kühnel, A., Teckentrup, V., Neuser, M. P., Huys, Q. J. M., Burrasch, C., Walter, M., & Kroemer, N. B. (2020). Stimulation of the vagus nerve reduces learning in a go/no-go reinforcement learning task. European Neuropsychopharmacology, 35, 17–29. 10.1016/j.euroneuro.2020.03.023

Laborde, S., Mosley, E., & Thayer, J. F. (2017). Heart Rate Variability and Cardiac Vagal Tone in Psychophysiological Research – Recommendations for Experiment Planning, Data Analysis, and Data Reporting. Frontiers in Psychology, 08. 10.3389/fpsyg.2017.00213

Lanska, D. J. (2002). JL Corning and vagal nerve stimulation for seizures in the 1880s. Neurology, 58(3), 452–459.

Lee, J. H., Cheng, K.-L., Choi, Y. J., & Baek, J. H. (2017). High-resolution Imaging of Neural Anatomy and Pathology of the Neck. Korean Journal of Radiology, 18(1), 180–193. 10.3348/kjr.2017.18.1.180

Legrand, N., Nikolova, N., Correa, C., Brændholt, M., Stuckert, A., Kildahl, N., Vejlø, M., Fardo, F., & Allen, M. (2022). The heart rate discrimination task: A psychophysical method to estimate the accuracy and precision of interoceptive beliefs. Biological Psychology, 168, 108239. 10.1016/j.biopsycho.2021.108239

Lenox, R. H., & Frazer, A. (2002). Mechanism of action of antidepressants and mood stabilizers. Neuropsychopharmacology: The Fifth Generation of Progress, 1139–1163.

Levy, M. N. (1971). Sympathetic-Parasympathetic Interactions in the Heart. Circulation Research, 29(5), 437–445. 10.1161/01.RES.29.5.437

Livermore, J. J. A., Skora, L. I., Adamatzky, K., Garfinkel, S. N., Critchley, H. D., & Campbell-Meiklejohn, D. (2024). General and anxiety-linked influences of acute serotonin reuptake inhibition on neural responses associated with attended visceral sensation. Translational Psychiatry, 14(1), 1–11. 10.1038/s41398-024-02971-3

Llanos, F., McHaney, J. R., Schuerman, W. L., Yi, H. G., Leonard, M. K., & Chandrasekaran, B. (2020). Non-invasive peripheral nerve stimulation selectively enhances speech category learning in adults. Npj Science of Learning, 5(1), 12. 10.1038/s41539-020-0070-0

Machhada, A., Ang, R., Ackland, G. L., Ninkina, N., Buchman, V. L., Lythgoe, M. F., Trapp, S., Tinker, A., Marina, N., & Gourine, A. V. (2015). Control of ventricular excitability by neurons of the dorsal motor nucleus of the vagus nerve. Heart Rhythm, 12(11), 2285–2293. 10.1016/j.hrthm.2015.06.005

Malik, M. (1996). Task force of the European society of cardiology and the north American society of pacing and electrophysiology. Heart rate variability. Standards of measurement, physiological interpretation, and clinical use. Eur Heart J., 17, 354–381.

Malik, M. (1998). Clinical guide to cardiac autonomic tests (Vol. 206). Springer Science & Business Media.

Manta, S., Dong, J., Debonnel, G., & Blier, P. (2009). Enhancement of the function of rat serotonin and norepinephrine neurons by sustained vagus nerve stimulation. Journal of Psychiatry and Neuroscience, 34(4), 272–280. 10.1139/jpn.0936

Mazzone, S. B., & Undem, B. J. (2016). Vagal Afferent Innervation of the Airways in Health and Disease. Physiological Reviews, 96(3), 975–1024. 10.1152/physrev.00039.2015

McIntyre, C. K., McGaugh, J. L., & Williams, C. L. (2012). Interacting brain systems modulate memory consolidation. *Neuroscience & Biobehavioral Reviews*, Memory Formation, 36(7), 1750–1762. 10.1016/j.neubiorev.2011.11.001

Menon, V., & Uddin, L. Q. (2010). Saliency, switching, attention and control: A network model of insula function. Brain Structure and Function, 214(5), 655–667. 10.1007/s00429-010-0262-0

Mercante, B., Ginatempo, F., Manca, A., Melis, F., Enrico, P., & Deriu, F. (2018). Anatomo-Physiologic Basis for Auricular Stimulation. Medical Acupuncture, 30(3), 141–150. 10.1089/acu.2017.1254

Montoya, P., Schandry, R., & Müller, A. (1993). Heartbeat evoked potentials (HEP): Topography and influence of cardiac awareness and focus of attention. Electroencephalography and Clinical Neurophysiology/Evoked Potentials Section, 88(3), 163–172. 10.1016/0168-5597(93)90001-6

Müller-Schrader, M., Petzschner, F. H., Heinzle, J., Kasper, L., Wellstein, K. V., Bayer, J., Engel, M., Bianchi, S., Weber, L. A., Pruessmann, K. P., & Stephan, K. E. (2025). Differences in layer-specific activation of the insula during interoceptive vs. Exteroceptive attention (p. 2025.10.08.679044). bioRxiv. 10.1101/2025.10.08.679044

Murphy, J., Brewer, R., Plans, D., Khalsa, S. S., & Catmur, C. (n.d.). Testing the independence of self-reported interoceptive accuracy and attention.

Murray, A. R., Atkinson, L., Mahadi, M. K., Deuchars, S. A., & Deuchars, J. (2016). The strange case of the ear and the heart: The auricular vagus nerve and its influence on cardiac control. Autonomic Neuroscience, 199, 48–53. 10.1016/j.autneu.2016.06.004

Nemeroff, C. B., Mayberg, H. S., Krahl, S. E., McNamara, J., Frazer, A., Henry, T. R., George, M. S., Charney, D. S., & Brannan, S. K. (2006). VNS Therapy in Treatment-Resistant Depression: Clinical Evidence and Putative Neurobiological Mechanisms. Neuropsychopharmacology, 31(7), 1345–1355. 10.1038/sj.npp.1301082

Ness, T. J., Fillingim, R. B., Randich, A., Backensto, E. M., & Faught, E. (2000). Low intensity vagal nerve stimulation lowers human thermal pain thresholds. Pain, 86(1), 81–85. 10.1016/S0304-3959(00)00237-2

Obst, M. A., Heldmann, M., Alicart, H., Tittgemeyer, M., & Münte, T. F. (2020). Effect of Short-Term Transcutaneous Vagus Nerve Stimulation (tVNS) on Brain Processing of Food Cues: An Electrophysiological Study. Frontiers in Human Neuroscience, 14. https://www.frontiersin.org/articles/10.3389/fnhum.2020.00206

Paciorek, A., & Skora, L. (2020). Vagus Nerve Stimulation as a Gateway to Interoception. Frontiers in Psychology, 11. https://www.frontiersin.org/articles/10.3389/fpsyg.2020.01659

Park, J., Seok, H. S., Kim, S.-S., & Shin, H. (2022). Photoplethysmogram Analysis and Applications: An Integrative Review. Frontiers in Physiology, 12, 808451. 10.3389/fphys.2021.808451

Paulus, M. P., & Stein, M. B. (2010). Interoception in anxiety and depression. Brain Structure and Function, 214(5–6), 451–463. 10.1007/s00429-010-0258-9

Pavlov, V. A., & Tracey, K. J. (2012). The vagus nerve and the inflammatory reflex—Linking immunity and metabolism. Nature Reviews Endocrinology, 8(12), 743–754. 10.1038/nrendo.2012.189

Penry, J. K., & Dean, J. C. (1990). Prevention of Intractable Partial Seizures by Intermittent Vagal Stimulation in Humans: Preliminary Results. Epilepsia, 31(s2), S40–S43. 10.1111/j.1528-1157.1990.tb05848.x

Petzschner, F., Critchley, H., & Tallon-Baudry, C. (2022). Interoception. Scholarpedia, 17(5), 55569. 10.4249/scholarpedia.55569

Petzschner, F. H., Weber, L. A. E., Gard, T., & Stephan, K. E. (2017). Computational Psychosomatics and Computational Psychiatry: Toward a Joint Framework for Differential Diagnosis. *Biological Psychiatry*, Computational Psychiatry, 82(6), 421–430. 10.1016/j.biopsych.2017.05.012

Petzschner, F. H., Weber, L. A., Wellstein, K. V., Paolini, G., Do, C. T., & Stephan, K. E. (2019). Focus of attention modulates the heartbeat evoked potential. NeuroImage, 186, 595–606. 10.1016/j.neuroimage.2018.11.037

Peuker, E. T., & Filler, T. J. (2002). The nerve supply of the human auricle. Clinical Anatomy, 15(1), 35–37. 10.1002/ca.1089

Pezzulo, G., Rigoli, F., & Friston, K. (2015). Active Inference, homeostatic regulation and adaptive behavioural control. Progress in Neurobiology, 134, 17–35. 10.1016/j.pneurobio.2015.09.001

Poppa, T., Benschop, L., Horczak, P., Vanderhasselt, M.-A., Carrette, E., Bechara, A., Baeken, C., & Vonck, K. (2022). Auricular transcutaneous vagus nerve stimulation modulates the heart-evoked potential. Brain Stimulation, 15(1), 260–269. 10.1016/j.brs.2021.12.004

Richter, C. G., Babo-Rebelo, M., Schwartz, D., & Tallon-Baudry, C. (2017). Phase-amplitude coupling at the organism level: The amplitude of spontaneous alpha rhythm fluctuations varies with the phase of the infra-slow gastric basal rhythm. NeuroImage, 146, 951–958. 10.1016/j.neuroimage.2016.08.043

Rossetti, N., Song, W., Schnepel, P., Jayaprakash, N., Koutsouras, D. A., Fichman, M., Wong, J., Levy, T., Elgohary, M., Qanud, K., Giannotti, A., Barbe, M. F., Chen, F. L., Langereis, G., Datta-Chaudhuri, T., Mihajlović, V., & Zanos, S. (2025). Control of spatiotemporal activation of organ-specific fibers in the swine vagus nerve by intermittent interferential current stimulation. Nature Communications, 16(1), 4419. 10.1038/s41467-025-59595-4

Sackeim, H. A., Rush, A. J., George, M. S., Marangell, L. B., Husain, M. M., Nahas, Z., Johnson, C. R., Seidman, S., Giller, C., Haines, S., Simpson, R. K., & Goodman, R. R. (2001). Vagus Nerve Stimulation (VNS^TM^) for Treatment-Resistant Depression: Efficacy, Side Effects, and Predictors of Outcome. Neuropsychopharmacology, 25(5), 713–728. 10.1016/S0893-133X(01)00271-8

Savitzky, A.; Golay, M. J. E. (1964). Smoothing and Differentiation. Anal. Chem, 36(8), 1627–1639.

Schandry, R. (1981). Heart Beat Perception and Emotional Experience. Psychophysiology, 18(4), 483–488. 10.1111/j.1469-8986.1981.tb02486.x

Sclocco, R., Garcia, R. G., Kettner, N. W., Isenburg, K., Fisher, H. P., Hubbard, C. S., Ay, I., Polimeni, J. R., Goldstein, J., Makris, N., Toschi, N., Barbieri, R., & Napadow, V. (2019). The influence of respiration on brainstem and cardiovagal response to auricular vagus nerve stimulation: A multimodal ultrahigh-field (7T) fMRI study. Brain Stimulation, 12(4), 911–921. 10.1016/j.brs.2019.02.003

Sennesh, E., Theriault, J., Brooks, D., van de Meent, J.-W., Barrett, L. F., & Quigley, K. S. (2022). Interoception as modeling, allostasis as control. Biological Psychology, 167, 108242. 10.1016/j.biopsycho.2021.108242

Seth, A. K., Suzuki, K., & Critchley, H. D. (2012). An Interoceptive Predictive Coding Model of Conscious Presence. Frontiers in Psychology, 2. 10.3389/fpsyg.2011.00395

Shen, L.-L., Sun, J.-B., Yang, X.-J., Deng, H., Qin, W., Du, M.-Y., Meng, L.-X., Li, N., Guo, X.-Y., Qiao, W.-Z., Yang, W.-Q., Liu, P., & Zeng, X. (2022). Reassessment of the Effect of Transcutaneous Auricular Vagus Nerve Stimulation Using a Novel Burst Paradigm on Cardiac Autonomic Function in Healthy Young Adults. Neuromodulation: Technology at the Neural Interface, 25(3), 433–442. 10.1111/ner.13521

Smith, R., Mayeli, A., Taylor, S., Al Zoubi, O., Naegele, J., & Khalsa, S. S. (2021). Gut inference: A computational modelling approach. Biological Psychology, 164, 108152. 10.1016/j.biopsycho.2021.108152

Stephan, K. E., Manjaly, Z. M., Mathys, C. D., Weber, L. A. E., Paliwal, S., Gard, T., Tittgemeyer, M., Fleming, S. M., Haker, H., Seth, A. K., & Petzschner, F. H. (2016). Allostatic Self-efficacy: A Metacognitive Theory of Dyshomeostasis-Induced Fatigue and Depression. Frontiers in Human Neuroscience, 10. 10.3389/fnhum.2016.00550

Sterling, P. (2012). Allostasis: A model of predictive regulation. *Physiology & Behavior*, Allostasis and Allostatic Load, 106(1), 5–15. 10.1016/j.physbeh.2011.06.004

Sterpenich, V., D’Argembeau, A., Desseilles, M., Balteau, E., Albouy, G., Vandewalle, G., Degueldre, C., Luxen, A., Collette, F., & Maquet, P. (2006). The Locus Ceruleus Is Involved in the Successful Retrieval of Emotional Memories in Humans. The Journal of Neuroscience, 26(28), 7416–7423. 10.1523/JNEUROSCI.1001-06.2006

Széles, J. C., Kampusch, S., Thürk, F., Clodi, C., Thomas, N., Fichtenbauer, S., Schwanzer, C., Schwarzenberger, S., Neumayer, C., & Kaniusas, E. (2021). Bursted auricular vagus nerve stimulation alters heart rate variability in healthy subjects. Physiological Measurement, 42(10), 105002. 10.1088/1361-6579/ac24e6

Teed, A. R., Feinstein, J. S., Puhl, M., Lapidus, R. C., Upshaw, V., Kuplicki, R. T., Bodurka, J., Ajijola, O. A., Kaye, W. H., Thompson, W. K., Paulus, M. P., & Khalsa, S. S. (2022). Association of Generalized Anxiety Disorder With Autonomic Hypersensitivity and Blunted Ventromedial Prefrontal Cortex Activity During Peripheral Adrenergic Stimulation: A Randomized Clinical Trial. JAMA Psychiatry, 79(4), 323–332. 10.1001/jamapsychiatry.2021.4225

Thayer, J. F., & Lane, R. D. (2009). Claude Bernard and the heart–brain connection: Further elaboration of a model of neurovisceral integration. Neuroscience & Biobehavioral Reviews, The Inevitable Link between Heart and Behavior: New Insights from Biomedical Research and Implications for Clinical Practice, 33(2), 81–88. 10.1016/j.neubiorev.2008.08.004

Tsakiris, M., & Critchley, H. (2016). Interoception beyond homeostasis: Affect, cognition and mental health. Philosophical Transactions of the Royal Society B: Biological Sciences, 371(1708), 20160002. 10.1098/rstb.2016.0002

Ventura-Bort, C., Wirkner, J., Genheimer, H., Wendt, J., Hamm, A. O., & Weymar, M. (2018). Effects of Transcutaneous Vagus Nerve Stimulation (tVNS) on the P300 and Alpha-Amylase Level: A Pilot Study. Frontiers in Human Neuroscience, 12. https://www.frontiersin.org/articles/10.3389/fnhum.2018.00202

Verlinden, T. J. M., Rijkers, K., Hoogland, G., & Herrler, A. (2016). Morphology of the human cervical vagus nerve: Implications for vagus nerve stimulation treatment. Acta Neurologica Scandinavica, 133(3), 173–182. 10.1111/ane.12462

Verma, N., Mudge, J. D., Kasole, M., Chen, R. C., Blanz, S. L., Trevathan, J. K., Lovett, E. G., Williams, J. C., & Ludwig, K. A. (2021). Auricular Vagus Neuromodulation—A Systematic Review on Quality of Evidence and Clinical Effects. Frontiers in Neuroscience, 15. 10.3389/fnins.2021.664740

Vlemincx, E., Van Diest, I., Lehrer, P. M., Aubert, A. E., & Van den Bergh, O. (2010). Respiratory variability preceding and following sighs: A resetter hypothesis. Biological Psychology, 84(1), 82–87. 10.1016/j.biopsycho.2009.09.002

Vlemincx, E., Van Diest, I., & Van den Bergh, O. (2012). Imposing Respiratory Variability Patterns. Applied Psychophysiology and Biofeedback, 37(3), 153–160. 10.1007/s10484-012-9187-0

Wang, R. L., & Chang, R. B. (2024). The Coding Logic of Interoception. Annual Review of Physiology, 86(Volume 86, 2024), 301–327. 10.1146/annurev-physiol-042222-023455

Warren, C. V., Maraver, M. J., de Luca, A., & Kopp, B. (2020). The Effect of Transcutaneous Auricular Vagal Nerve Stimulation (taVNS) on P3 Event-Related Potentials during a Bayesian Oddball Task. Brain Sciences, 10(6), Article 6. 10.3390/brainsci10060404

Weber, I., Niehaus, H., Krause, K., Molitor, L., Peper, M., Schmidt, L., Hakel, L., Timmermann, L., Menzler, K., Knake, S., & Oehrn, C. R. (2021). Trust your gut: Vagal nerve stimulation in humans improves reinforcement learning. Brain Communications, 3(2), fcab039. 10.1093/braincomms/fcab039

Wellstein, K. V., Iglesias, S., Petzschner, F. H., & Stephan, K. E. (2023). Analysis plan: Perception and physiological responses to percutaneous vagus nerve stimulation. 10.5281/zenodo.7956074

Weng, H. Y., Feldman, J. L., Leggio, L., Napadow, V., Park, J., & Price, C. J. (2021). Interventions and Manipulations of Interoception. Trends in Neurosciences, 44(1), 52–62. 10.1016/j.tins.2020.09.010

Wheless, J. W., Gienapp, A. J., & Ryvlin, P. (2018). Vagus nerve stimulation (VNS) therapy update. *Epilepsy & Behavior*, Neurostimulation for Epilepsy, 88, 2–10. 10.1016/j.yebeh.2018.06.032

Winer, B. J. (1962). Latin squares and related designs. In Statistical principles in experimental design (pp. 514–577). McGraw-Hill Book Company. 10.1037/11774-010

Wolf, V., Kühnel, A., Teckentrup, V., Koenig, J., & Kroemer, N. B. (2021). Does transcutaneous auricular vagus nerve stimulation affect vagally mediated heart rate variability? A living and interactive Bayesian meta-analysis. Psychophysiology, 58(11), e13933. 10.1111/psyp.13933

Yakunina, N., Kim, S. S., & Nam, E.-C. (2017). Optimization of Transcutaneous Vagus Nerve Stimulation Using Functional MRI. Neuromodulation: Technology at the Neural Interface, 20(3), 290–300. 10.1111/ner.12541

Yakunina, N., Kim, S. S., & Nam, E.-C. (2018). BOLD fMRI effects of transcutaneous vagus nerve stimulation in patients with chronic tinnitus. PLOS ONE, 13(11), e0207281. 10.1371/journal.pone.0207281

Yap, J. Y. Y., Keatch, C., Lambert, E., Woods, W., Stoddart, P. R., & Kameneva, T. (2020). Critical Review of Transcutaneous Vagus Nerve Stimulation: Challenges for Translation to Clinical Practice. Frontiers in Neuroscience, 14, 284. 10.3389/fnins.2020.00284

Yates, A. J., Jones, K. E., Marie, G. V., & Hogben, J. H. (1985). Detection of the Heartbeat and Events in the Cardiac Cycle. Psychophysiology, 22(5), 561–567. 10.1111/j.1469-8986.1985.tb01651.x

Zhao, Q., Yu, C. D., Wang, R., Xu, Q. J., Dai Pra, R., Zhang, L., & Chang, R. B. (2022). A multidimensional coding architecture of the vagal interoceptive system. Nature, 603(7903), 878–884. 10.1038/s41586-022-04515-5

